# All-atom biomolecular foundation models learn biological handedness, not 3D chirality

**DOI:** 10.64898/2026.12.14.773885

**Authors:** Ding Wang, Junru Jin, Xuyang Ma, Dingshuo Chen, Jianbo Qiao, Leyi Wei, Shu Wu, Qiang Liu

**Affiliations:** New Laboratory of Pattern Recognition (NLPR), State Key Laboratory of Multimodal Artificial Intelligence Systems (MAIS), Institute of Automation, Chinese Academy of Sciences, Beijing, China; School of Artificial Intelligence, University of Chinese Academy of Sciences, Beijing, China; School of Software, Shandong University, Jinan, China; School of Advanced Interdisciplinary Sciences, University of Chinese Academy of Sciences, Beijing, China; School of Chemical Sciences, University of Chinese Academy of Sciences, Beijing, China; School of Computer Software, Tianjin University, Tianjin 300350, China; Faculty of Applied Sciences, Macao Polytechnic University, Macao SAR, China; Engineering Research Centre of Applied Technology on Machine Translation and Artificial Intelligence, Macao Polytechnic University, Macao SAR, China

## Abstract

Three-dimensional chirality governs drug potency and macromolecular folding, yet whether all-atom foundation models learn chiral physics or reflect biological handedness bias remains untested. Across six open-weight architectures and four scales, every model silently rewrites disfavored stereoisomers into pocket-preferred hands (chiral laundering), inverting distomers 2.3- to 5.3-fold more often than eutomers. Reading this rewriting direction alone selects the active enantiomer in 43 of 51 activity cliffs and generalizes to 2024–2026 patents, while the same prior disrupts *de novo* design, atropisomers, sulfoxides, D-peptides and mirror-image proteins. Reverse-diffusion trajectories reveal why: chirality-blind trunks pre-lock pocket side chains from step 0, anchoring ligand scaffolds near 2.5 Å before steric caging forces inversion near 1.2 Å. Guided by this bifurcation window, we introduce MirrorBind to pair valid 3D generation with stereoselective scoring. Its training-free sampler (PlasticReseat) restores stereochemistry across Boltz-2, Protenix-v1 (88–96% PoseBusters validity), four chiral motifs and *de novo* refolding, while steric strain and a zero-achiral-drift calibration layer (MirrorBind-Aff) lift joint validity and top-1 selection 13-fold across 2^*k*^ drug series. Probing up to 48 backbone layers via LoRA suppresses local D-to-L flips yet leaves global mirror folds and tight-pocket biases intact, explaining why inference-time control is essential today and motivating more symmetric training strategies.

## Introduction

Chirality defines the geometric symmetry breaking of biological matter. Small-molecule drug enantiomers share identical two-dimensional graphs yet routinely differ by 100- to 10,000-fold in binding affinity inside chiral L-amino-acid pockets^1^. Hindered biaryl axes produce configurationally stable atropisomers—including clinical KRAS G12C, BTK and MCL-1 inhibitors—whose axial twist dictates potency^2–4^. In heterochiral therapeutics, protease-resistant D-peptides and D-miniproteins fold into left-handed α-helices with positive backbone φ angles^5–7^, while exact whole-system parity demands that reflecting receptor and ligand together leaves fold geometry and binding free energy completely unchanged.

All-atom biomolecular foundation models, including AlphaFold 3^8^, RoseTTAFold All-Atom (RFAA)^9^, RoseTTAFold 3 (RF3)^10^, Boltz-2^11^, OpenFold3^12^, Protenix^13^, Chai-1^14^ and *de novo* binder generators such as BoltzGen-1^15^, now anchor structure prediction, lead optimization and protein design alongside neural affinity scorers such as PBCNet2.0^16^ and Nesso-1^17^. Earlier cheminformatics networks showed that signed three-dimensional features can separate small-molecule enantiomers^18–20^, and specialized pipelines have advanced heterochiral D-peptide modeling^5–7,21^. Within general structure predictors, RFAA and RF3 introduced per-step tetrahedral chiral gradients, with RF3 adding 2% mirror-reflection augmentation during training^9,10^, while recent inference-time guidance methods apply local tetrahedral restraints or projections during reverse diffusion^13,22–26^. Yet whether biomolecular foundation models genuinely learn three-dimensional chiral physics across point, pyramidal, axial, polymer and mirror-world scales, and how stereochemical errors affect affinity scoring and *de novo* design, remains untested.

Two geometric reflections distinguish representation limits from learned priors^27–29^. Holding an L-protein receptor fixed while inverting only the ligand produces diastereomeric complexes whose interatomic distances change, so even an *O*(3)-invariant scorer can in principle distinguish them. Across 51 stereochemically intact activity cliffs, inverting only the ligand inside fixed Boltz-2 L-protein coordinates shifts protein–ligand cross-distances by 0.9–2.3 Å, yet the affinity head shifts by only 0.037 log units on average, one-third of its single-molecule seed noise (Extended Data Fig. 1b). Worse still, generative co-folding models actively rewrite disfavored stereoisomers into the pocket-preferred hand at high confidence. Reflecting receptor and ligand together offers a complementary, ground-truth-free test: every pairwise distance stays identical, so any shift in fold or score directly exposes a learned preference for biological handedness.

Here we diagnose this failure across six open-weight foundation models and four length scales (Fig. 1a), trace it to a shared reverse-diffusion mechanism and introduce MirrorBind, a two-stage framework that pairs valid 3D stereochemical generation with stereoselective potency readout. First, benchmarking historical activity cliffs, 2024–2026 patents and *de novo* binder pipelines shows that chiral laundering pervades current predictors and affinity scorers and intensifies across atropisomers, sulfoxides, D-peptides and mirror-image proteins. Second, trajectory analysis across three independent diffusion architectures uncovers step-0 pre-locking of first-shell pocket side chains, a shared Ångström bifurcation window and first-shell steric-cage causality. Third, exploiting this window, MirrorBind uses a training-free sampler (PlasticReseat) to restore physically valid stereochemistry across architectures, all four chiral motifs and *de novo* refolding without retraining; systematic LoRA probes spanning 0 to 48 Pairformer layers then test whether post-hoc weight adaptation can replace inference-time control, separating plastic local stereochemistry from entrenched global handedness. Finally, because intact 3D geometry alone does not rescue blind affinity heads, MirrorBind converts fixed-scaffold steric frustration into training-free isomer ranking across full 2^*k*^ drug series and pairs it with a lightweight, zero-achiral-drift calibration module (MirrorBind-Aff) for quantitative potency prediction.

**Fig. 1.**
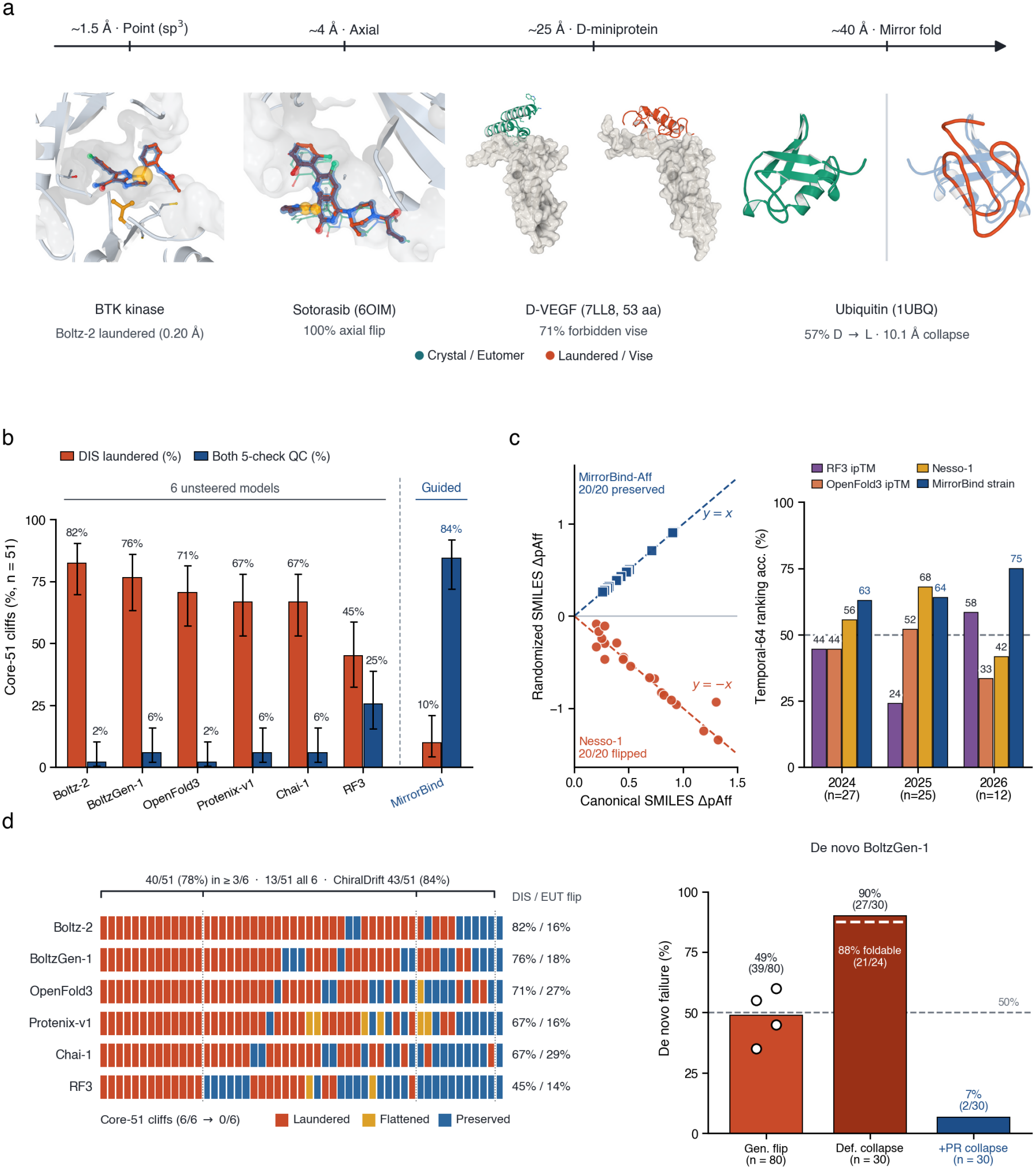
Chiral laundering pervades structure prediction, affinity scoring and *de novo* design. **a**, Four-scale panorama spanning ∼1.5 to ∼40 Å with crystal or eutomer references in teal and laundered or vise predictions in vermilion: sp^3^ laundering in BTK kinase, axial flip of sotorasib in KRAS G12C (PDB 6OIM), Ramachandran vise in 53-residue D-VEGF (PDB 7LL8) and mirror collapse of all-D ubiquitin (PDB 1UBQ). **b**, Core-51 comparison across six unsteered foundation models (single-sample runs paired with RF3 top-1 of three samples) and guided three-particle MirrorBind, showing distomer laundering in vermilion and joint five-criterion validity in navy with 95% Wilson intervals across 51 cliffs. **c**, Left, randomized-SMILES test on 20 ChiralBench-150 hits comparing Nesso-1 and MirrorBind-Aff. Right, Temporal-64 directional ranking accuracy by patent year across RF3 ipTM, OpenFold3 ipTM, Nesso-1 and MirrorBind strain relative to 50% chance (dashed line). **d**, Left, six-model Core-51 consensus barcode ordered by laundering count alongside per-model distomer versus eutomer flip rates and anonymous ChiralDrift accuracy. Right, BoltzGen-1 *de novo* generator flips across 80 designs for four drugs (circles) and refolding collapse across 30 target-preserving designs under default Boltz-2 versus PlasticReseat, with the dashed line marking the 24 foldable designs.

## Results

### Chiral laundering pervades structure prediction, affinity scoring and *de novo* design

To test stereochemical recognition without two-dimensional shortcuts or data leakage, we assembled matched-assay benchmarks in which every stereoisomer pair shares an identical flat molecular graph (Methods and Supplementary Table 1). ChiralBench-150 pairs 150 single-center enantiomer cliffs (≥ 50-fold potency ratio across 115 human targets, 90% absent from the PDB chemical dictionary) with 36 flat controls across 123 targets total, anchoring the unbiased 51-pair Core-51 cohort across seven target families. We also curated a matched 51-pair flat control set from the same binding pockets to neutralize two-dimensional descriptors and unbound solvent accessibility, alongside 50 multi-chiral enantiomer and epimer cliffs to test center-level selectivity. To evaluate generalization beyond model training cutoffs, Temporal-140 collects 140 pairs from 2024–2026 patents across 23 unseen targets with zero hits in the PDB chemical dictionary and no overlap with our training set; its ≥ 20-fold stratum defines Temporal-64, comprising 32 enantiomers and 32 epimers, 37 of which were published in 2025–2026. By contrast, 93% of ChiralBench-150 pairs already appear in pre-2024 ChEMBL records, confirming that native scoring failures occur even in-distribution.

We benchmarked six open-weight all-atom foundation models: Boltz-2, BoltzGen-1, OpenFold3, Protenix-v1, Chai-1 and RoseTTAFold 3. Across Core-51, unsteered co-folding systematically rewrote distomers into eutomers rather than erring symmetrically (Fig. 1b, d and Supplementary Table 2). Seventy-eight percent of distomers (40 of 51) were silently inverted by at least three architectures and 25% (13 of 51) unanimously across all six, with every model inverting distomers 2.3- to 5.3-fold more often than eutomers. Default Boltz-2 inverted 82% of distomers versus 16% of eutomers, collapsing both hands within 0.04 Å and passing joint five-criterion validity on only 2% of pairs. BoltzGen-1, OpenFold3, Protenix-v1 and Chai-1 similarly inverted 67–76% of distomers and stalled at 2–6% joint validity. Even RF3, trained with tetrahedral chiral gradients and 2% mirror augmentation, inverted 45% of distomers versus 14% of eutomers and reached only 25% joint validity.

Neither input format nor random seed noise accounted for this bias. Replacing SMILES with PDB chemical dictionary conformers left Boltz-2 flipping three-quarters of distomers at 50% affinity accuracy (Extended Data Fig. 1a). On multi-chiral epimers, Boltz-2 selectively inverted the single potency-cliff stereocenter while sparing shared spectator centers (61% versus 27%, odds ratio 4.3). This directional asymmetry exposes a striking paradox: although no model’s native confidence head separated eutomers from distomers on Core-51, reading the anonymous direction of unsteered rewriting across the six models (ChiralDrift) identified the more potent enantiomer in 43 of 51 cliffs (84%) without training, and unanimous four-architecture consensus reached 89% (24 of 27).

On recent patent chemistry, native co-folding and scoring deteriorated further (Fig. 1c and Extended Data Fig. 1c). Across Temporal-64, RF3 dropped to 25% joint stereochemical preservation and 16% joint validity (0 of 12 valid in 2026), while its native ipTM slightly favored distomers at 39%. OpenFold3 collapsed 88% of Temporal-140 pairs within 0.09 Å and fell to 33% accuracy in 2026. Transferring the anonymous ChiralDrift rule frozen from Core-51 across Boltz-2, OpenFold3 and RF3 on unseen Temporal-64 recovered 71% of decisive pairs under strict binary voting (36 of 51) and 75% under per-center voting (40 of 53; Supplementary Table 2). Training-free conformational strain (MirrorBind strain) showed no temporal decay, climbing from 63% in 2024 to 75% in 2026 for 66% overall on Temporal-64 (Fig. 1c). Combining OpenFold3 drift with conformational strain and tetrahedral volume reached 73% across all 64 pairs. Dedicated three-dimensional scorers remained near chance: PBCNet2.0^16^ scored 55–59% on ChiralBench-150 and 48–55% on Temporal-64, while three-seed exact-mirror GNINA and Vina scored 55–60% on ChiralBench-150 and 50–52% on Temporal-64, well below conformational strain at 78% on ChiralBench-150 and 66% on Temporal-64.

One apparent exception turned out to be a string-order artifact (Fig. 1c). Nesso-1 reached 76% on canonical ChiralBench-150 SMILES but fell to 33% outside ChEMBL and declined across patent years on Temporal-140 from 59% in 2024 to 48% in 2026, dropping to 42% on 2026 Temporal-64 cliffs. Code inspection showed that Nesso-1 passes RDKit’s atom-order-dependent CW/CCW chiral tag directly into an *O*(3)-invariant distance encoder. When the top 20 ChiralBench-150 hits were re-serialized as chemically identical non-canonical SMILES that invert local CW/CCW tags, all 20 Nesso-1 predictions flipped from right to wrong, shifting individual scores by up to 1.5 log units (2.7 log units in pairwise affinity difference). Seventeen of 20 Temporal-140 hits inverted under the same permutation (Extended Data Fig. 1d), whereas MirrorBind-Aff left all 20 predictions unchanged.

The same stereochemical blind spot propagates into *de novo* protein design (Fig. 1d). When BoltzGen-1 generated 80 novel 90–110-residue binders against both enantiomers of four single-chiral drugs (propranolol, naproxen, escitalopram and an HTR2A cliff ligand), the generator inverted the requested target stereocenter in 39 of 80 designs (49%), a coin flip symmetric across (*R*) and (*S*) inputs. Refolding 30 target-preserving designs (60 target and mirror complexes, 24 with backbone self-consistency RMSD < 2 Å) through BoltzGen’s unsteered Boltz-2 filter collapsed both enantiomers onto one hand in 27 of 30 binders (90%), leaving only 10% passing PoseBusters v0.6.5^30^ validity and erasing enantiomeric selectivity. Substituting PlasticReseat into the refolding stage restored stereochemical fidelity, cutting collapse to 7% and lifting PoseBusters validity to 93% (Fig. 1d).

### Stereochemical failure escalates from biaryl axes to mirror-image proteins

Beyond tetrahedral carbon, stereochemical failure intensifies across axial, pyramidal, polymer and whole-protein scales (Fig. 2). We first examined nine clinical Class-3 biaryl atropisomers: four pure-axial drugs carrying no sp^3^ centers (including the KRAS G12C inhibitors ARS-1620 and opnurasib) and five atropdiastereomers (including sotorasib and divarasib). Standard SMILES omit axial chirality, eight of nine default Boltz-2 dictionary conformers store the opposite atropisomer and Boltz-2’s tetrahedral potential places no restraint on pure-axial bonds. Even when crystal-exact and mirror-inverted conformers were supplied explicitly, Boltz-2 laundered all clinical distomers under both default (45 of 45) and steered (9 of 9) sampling (Fig. 2a). Across 36 pure-axial PDB complexes with verified opposite-sign input coordinates, Boltz-2 preserved both atropisomers on zero of 36 complexes by default and three of 36 (8%) with potentials. RF3 delineated the exact boundary of tetrahedral gradients: it retained at least one trajectory on four of five sp^3^-bearing atropdiastereomers (all three trajectories on three of five), yet generated no chiral gradients on pure-axial bonds and laundered all 12 trajectories of the four pure-axial drugs onto the crystal conformer within 0.14 Å.

**Fig. 2.**
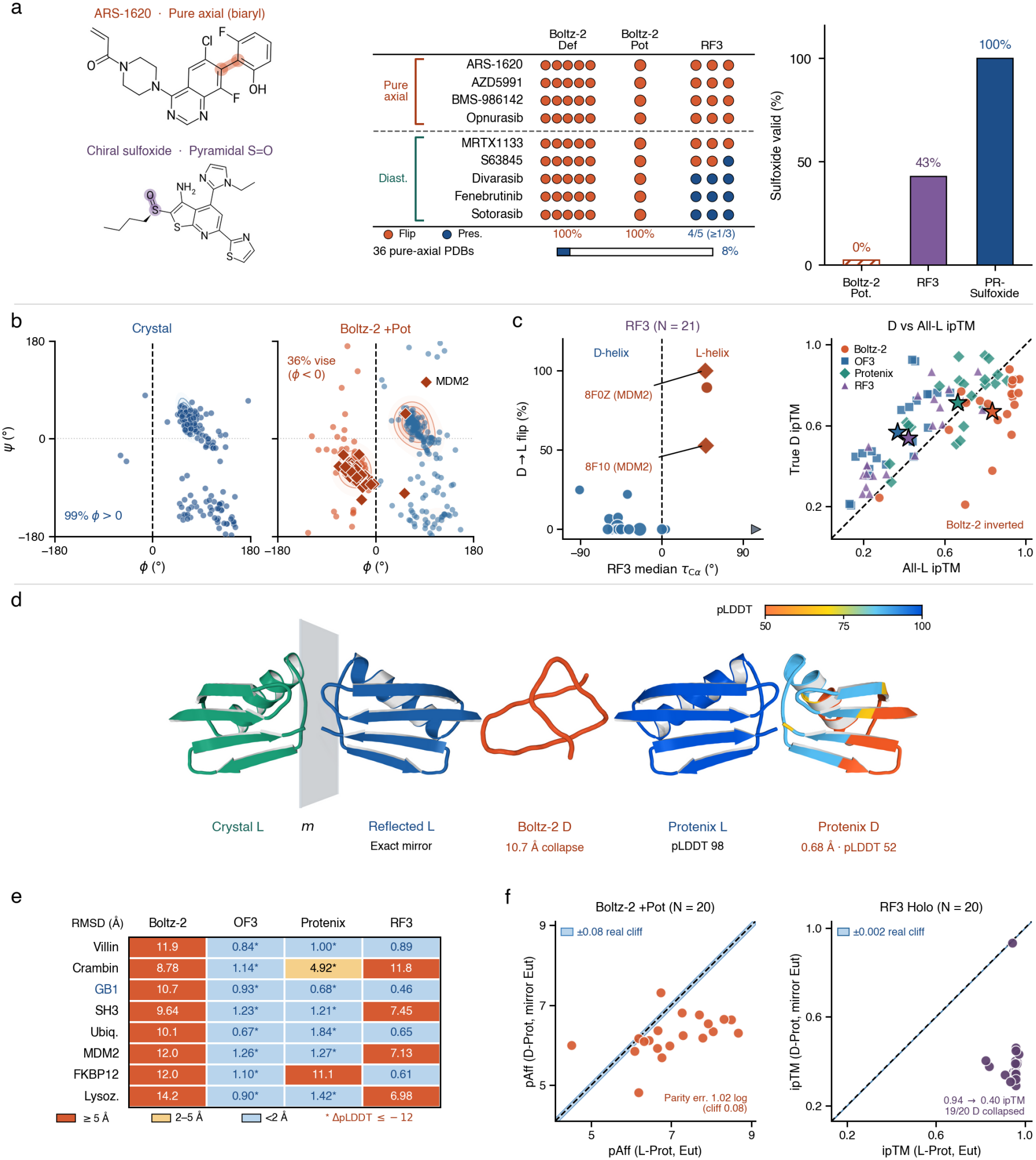
Stereochemical failure escalates from biaryl axes to mirror-image proteins. **a**, Left, hindered biaryl axis of ARS-1620 in vermilion and pyramidal chiral sulfoxide S=O in plum with stereo wedge. Middle, axial laundering across nine clinical Class-3 atropisomers (orange flipped, blue preserved; five default Boltz-2 samples, one steered sample and three RF3 samples per drug; top four pure axial, bottom five atropdiastereomers), with steered Boltz-2 preservation across 36 pure-axial PDB complexes below. Right, five-criterion validity across 14 sulfoxide complexes for steered Boltz-2, RF3 and PlasticReseat-Sulfoxide. **b**, Ramachandran φ and ψ distributions across 21 clinical D-peptides comparing crystal truth with steered Boltz-2; diamonds mark MDM2 complexes trapped in the negative-φ vise. **c**, Left, RF3 helical τ_Cα_ versus D-to-L flips across 21 D-peptides, highlighting MDM2 complexes 8F0Z and 8F10 and an extended peptide beyond 108° (gray right-pointing triangle). Right, all-L versus true D-peptide ipTM across 21 complexes and four architectures, with stars indicating means. **d**, Mirror-world GB1 gallery (PDB 1PGA) from identical MSA showing crystal L, exact reflected L reference across mirror plane *m*, Boltz-2 all-D collapse and Protenix-v1 all-L versus all-D colored by pLDDT. **e**, All-D apo mirror RMSD matrix across eight folds and four architectures colored by RMSD tier; asterisks mark folded structures with ΔpLDDT ≤ −12. **f**, Matched 20-pair holo mirror-world parity scatters comparing L-protein eutomer predictions against exact whole-system reflected D-protein mirror-eutomer predictions for steered Boltz-2 and RF3.

Steered Boltz-2 failures on Temporal-64 uncovered a second motif-wide defect in pyramidal three-coordinate chiral sulfoxides (Fig. 2a). Consistent with an earlier sulfonium report^11^, Boltz-2’s constraint builder invokes RDKit’s legacy CIP perception, assigning inverted handedness to every lone-pair sulfoxide. Across all 16 tested sulfoxides (seven matched receptor–ligand pairs plus the clinical drugs omeprazole and armodafinil), legacy CIP numbering imposed opposite sulfur restraints, yielding zero of 14 valid co-folded complexes and anti-ranking every prospective pair. RF3 retained sulfur handedness on nine of 14 sulfoxides but passed five-criterion validity on only six (43%; Supplementary Table 3).

At the polymer scale, we evaluated 21 high-resolution crystal structures of therapeutic D-peptides and D-miniproteins bound to nine L-protein receptor families, covering 353 D-amino acids with 99% positive backbone φ in crystal ground truth (Fig. 2b, c). Unsteered Boltz-2 inverted 21% of D-residues to L, lowered positive φ to 63% and inverted its confidence ranking, scoring wrong-handed all-L controls well above true D-peptides at mean ipTM 0.83 versus 0.67 (Fig. 2c). Enabling stereochemical potentials halted D-to-L flips but kept right-handed backbone helicity intact, trapping 36% of interior D-residues—including 90–100% on MDM2 complexes and 71% on 53-residue D-VEGF, PDB 7LL8 (Fig. 1a)—in a forbidden Ramachandran vise combining a D-side chain with negative φ (Fig. 2b). OpenFold3 at 4.8% flips and Protenix-v1 at 4.0% flips, 96% positive φ and D-over-L ipTM 0.72 versus 0.67 modeled left-handed D-helices far better overall, though they still inverted up to 50% and 25% of residues, respectively, on mixed or non-helical peptides (Extended Data Fig. 2c). Enabling Protenix-v1 Training-Free Guidance (TFG) reduced flips to zero of 353 with only 3.8% vise, confirming that Boltz-2’s 36% vise reflects a right-handed helix trunk bias. RF3 flipped 14% of residues overall and collapsed MDM2 complexes 8F0Z and 8F10 into right-handed L-helices with τ_Cα_ ≈ +48° (Fig. 2c).

Exact whole-system mirror parity broke in every architecture (Fig. 2d–f). Using identical UniRef30 alignments, we reflected eight single-domain apo folds spanning 546 chiral residues and 20 full 2 × 2 holo complexes. Boltz-2 collapsed all-D apo domains to an 11.3 Å median mirror RMSD, including 10.1 Å on ubiquitin as pTM fell from 0.91 to 0.19 (Fig. 2d, e). Token-matched coordinate reflection without non-canonical residue codes confirmed that this collapse lives in learned weights: Boltz-2 rewrote all 546 D-residues back to the L-protein within 0.18 Å (Extended Data Fig. 2b), whereas reflecting coordinates directly inside the affinity head gave exact zero shift. Across the 20 holo mirror squares, steered Boltz-2 produced a 1.02-log-unit mean parity error between physically identical mirrors against a 0.08-log-unit real cliff response, 12.7-fold larger (Fig. 2f).

Although OpenFold3 and Protenix-v1 folded most single-domain all-D domains to ∼1 Å mirror accuracy, both broke parity through severe confidence drops (Fig. 2d, e). OpenFold3 reached a 1.01 Å median mirror RMSD with a 25-point Cα pLDDT drop. Protenix-v1 folded six domains within 0.68–1.84 Å (including GB1 at 0.68 Å, where pLDDT fell from 98 to 52; Fig. 2d) and crambin to 4.92 Å, yet collapsed reproducibly on FKBP12 at 11.1 Å with 87% flips and dropped mean pLDDT across all eight folds by 38 points (Fig. 2e). Patching OpenFold3’s upstream sequence-builder bug^12^ restored input D-handedness from 41% to 100% while moving pLDDT by less than 0.2 points, confirming that the confidence loss comes from learned priors (Extended Data Fig. 2a). RF3 collapsed half of the all-D apo folds to 7–12 Å and collapsed all 19 full-length 262–326-residue all-D holo receptors, yielding a 19.9 Å median mirror Cα RMSD across the 20 pairs with only 114-residue MDM2 maintaining high ipTM, while cutting mean ipTM from 0.94 to 0.40 against a 0.002-point cliff response (Fig. 2f). Notably, RF3 ligand stereopreservation jumped from 35% inside tight L-pockets to 80% inside collapsed all-D receptors, independently implicating pocket steric caging in small-molecule laundering.

### A shared reverse-diffusion bifurcation window and first-shell steric cage

To uncover when and why models rewrite ligand chirality, we recorded 444 complete 200-step reverse-diffusion trajectories across Boltz-2 (all 51 Core-51 cliffs and 24 same-target flat controls, unsteered and steered), alongside 24 cliffs and 12 flats each in OpenFold3 and Protenix-v1 (Fig. 3a). Unsteered Boltz-2 laundered 80% of cliffs versus 46% of same-target flat controls, an odds ratio of 4.9, establishing that pocket steric frustration drives inversion.

**Fig. 3.**
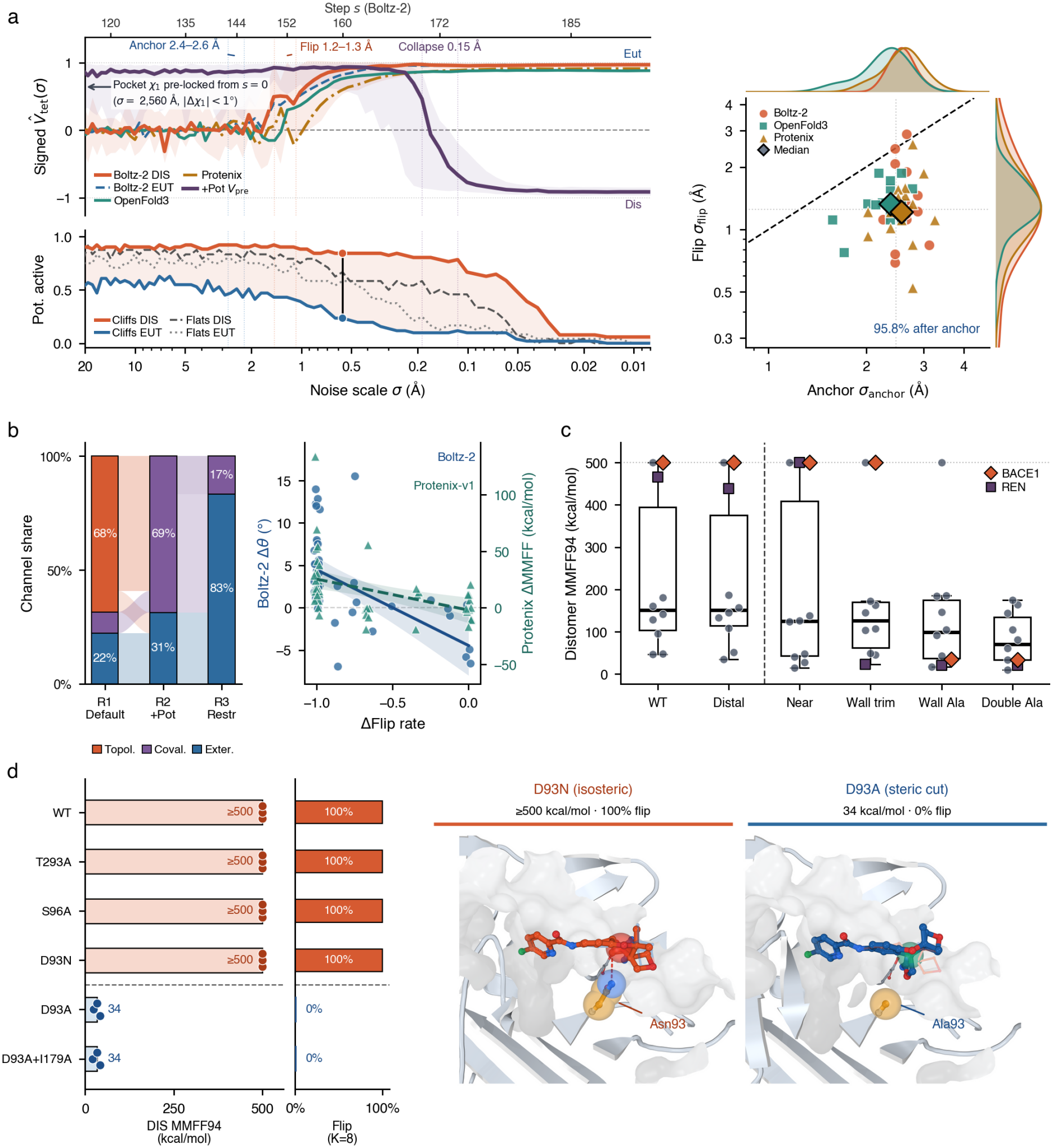
A shared reverse-diffusion bifurcation window, frustration channels and first-shell steric cage. **a**, Left top, median signed tetrahedral volume 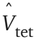 with interquartile bands versus physical noise scale σ across Boltz-2 (top axis, step *s*), OpenFold3 and Protenix-v1, plus Boltz-2 pre-guidance volume in plum, marking step-0 side-chain pre-locking, scaffold anchoring, chiral lock-in and late collapse. Left bottom, unilateral Boltz-2 potential activation on cliff distomers versus eutomers compared with symmetric flat controls. Right, paired σ_anchor_ versus σ_flip_ across 48 cliff trajectories with diamonds showing architecture medians. **b**, Left, frustration channel shares across unsteered sampling R1, default potentials R2 and conformer restraints R3 on 25 cliffs. Right, spillover from suppressed flips to covalent distortion across 51 cliffs in Boltz-2 and Protenix-v1. **c**, Six-arm virtual mutagenesis across ten targets showing median steered distomer strain across wild-type, distal, near-control, wall-trim, wall-Ala and double-Ala arms; boxes show interquartile ranges, whiskers extend to 1.5 interquartile ranges, and diamonds and squares highlight BACE1 and REN. **d**, Single-residue causality in BACE1 showing per-arm strain capped at 500 kcal mol^−1^ and unsteered flip rates on the left, paired with wild-type-like isosteric D93N and steric-cut D93A pockets on the right.

Although the three samplers use noise schedules offset by six to seven steps, mapping step index onto physical noise scale σ aligned all three architectures within ∼0.1 Å (Fig. 3a). In every model, the achiral ligand scaffold anchored in the pocket first at σ_anchor_ = 2.4–2.6 Å, followed six to eight steps later by irreversible chiral lock-in at σ_flip_ = 1.2–1.3 Å, with inversion strictly following anchoring in 46 of 48 matched cliff trajectories. Under Boltz-2’s default potentials, unilateral restraint activation on cliff distomers (active across 80% of late steps versus 34% for eutomers, whereas flat controls stayed symmetric) held 43 clamped distomers in opposition until a sharp collapse scale at σ^*^ = 0.15 Å, nearly ninefold later than the 1.29 Å scale of flat controls. Because global pose freedom had frozen 28 steps earlier, this late conflict resolved by flattening tetrahedra and bending covalent bond angles, raising bond-angle deviation to 4.95° versus 2.87° and frozen-heavy-atom strain to 72 versus 25 kcal mol^−1^.

First-shell pocket side chains within 5.6 Å explain why induced fit fails to accommodate the distomer (Fig. 3a). Across 144 trajectories, first-shell side chains acted as a nearly rigid wall between eutomer and distomer co-folds, shifting by a median |Δχ_1_| of only 0.81° in steered Boltz-2 with 96% rotamer conservation and 0.11° in Protenix-v1 with 100% conservation. Denoiser clean-coordinate estimates showed that the chirality-blind sequence-alignment and Pairformer trunk pre-locks pocket backbones and first-shell rotamers toward their final conformations from step 0 at σ = 2,560 Å, preceding ligand inversion in 34 of 36 trajectories. Even noisy stochastic side-chain iterates condensed below 15° some 14 steps before late chiral collapse at σ^*^ = 0.16 Å across the 24 tracked distomers (Extended Data Fig. 3c).

When chiral inversion is blocked, geometric frustration shifts quantitatively across three structural channels (Fig. 3b and Supplementary Data 1). Comparing unsteered sampling, sign-only potentials and full conformer restraints^23^ across 25 matched cliffs revealed a crisp handoff in dominant failure channel: 68% topological inversion without potentials, 69% covalent distortion under sign potentials and 83% intermolecular clashes or pose ejection under rigid conformer restraints. Pair-level frustration ranks stayed strongly concordant across all three regimes, and suppressed flipping predicted covalent strain spillover across all 51 cliffs in both Boltz-2 and guided Protenix-v1 (Fig. 3b and Supplementary Table 2).

Six-arm virtual pocket mutagenesis across ten diverse targets traced this frustration directly to a cooperative first-shell steric cage within 5.6 Å of the stereocenter (Fig. 3c, d and Extended Data Fig. 4). Under identical wild-type alignments, mutating distal residues 6–13 Å away had no effect on distomer strain, and across all ten targets the primary clashing side chain rotated by less than 2.0° between eutomer and distomer co-folds. By contrast, truncating first-shell walls relieved frustration directly: double-wall alanine substitutions halved median distomer strain from 151 to 71 kcal mol^−1^ relative to distal controls (Fig. 3c). Human BACE1 cleanly separated sterics from electrostatics across every replicate (Fig. 3d): wild-type Asp93 rotated by only 0.9° even at ≥ 500 kcal mol^−1^ distomer strain, and both distal controls and isosteric charge-neutralizing Asp93Asn stayed pinned at ≥ 500 kcal mol^−1^ with 100% laundering. Truncating the same residue to alanine (Asp93Ala) eliminated both strain (34 kcal mol^−1^) and laundering (zero of eight) while keeping the ligand bound within 1.4 Å. Across all ten targets, single-wall truncation abolished unsteered laundering outright in single-wall gated pockets (BACE1 and REN), whereas multi-contact pockets such as ESR1 relieved covalent strain while retaining trunk-driven laundering (Extended Data Fig. 4).

### Inference-time rescue across four motifs and full-trunk weight limits

Because chiral laundering arises from a sharp reverse-diffusion conflict inside a pre-locked pocket, restoring 3D stereochemistry poses a clear choice: intervene during sampling or adapt the pretrained weights. Earlier causal tests on 12 cliffs showed why naive sampling fixes fail: unsteered rewind resampling escaped the eutomer basin on only four of 12 cliffs, while turning potentials off early triggered immediate relapse in 42–75% of trajectories (Extended Data Fig. 3b). Default Boltz-2 potentials instead distort covalent geometry because aggressive tetrahedral steering persists down to 0.002 Å against a deadzoned geometry restraint and delayed clash repulsion. We therefore developed PlasticReseat, a training-free sampling module that lets the ligand relax and reseat inside the pocket. It combines smooth Huber-capped covalent guards (± 2% slack) and early clash repulsion with chiral steering across the bifurcation window that tapers smoothly below 0.12 Å into a gentle relapse guard (Fig. 4a). Three-particle PlasticReseat matched default three-particle potentials in runtime while running 1.7-fold faster than confrestr2^23^ (Supplementary Table 1).

**Fig. 4.**
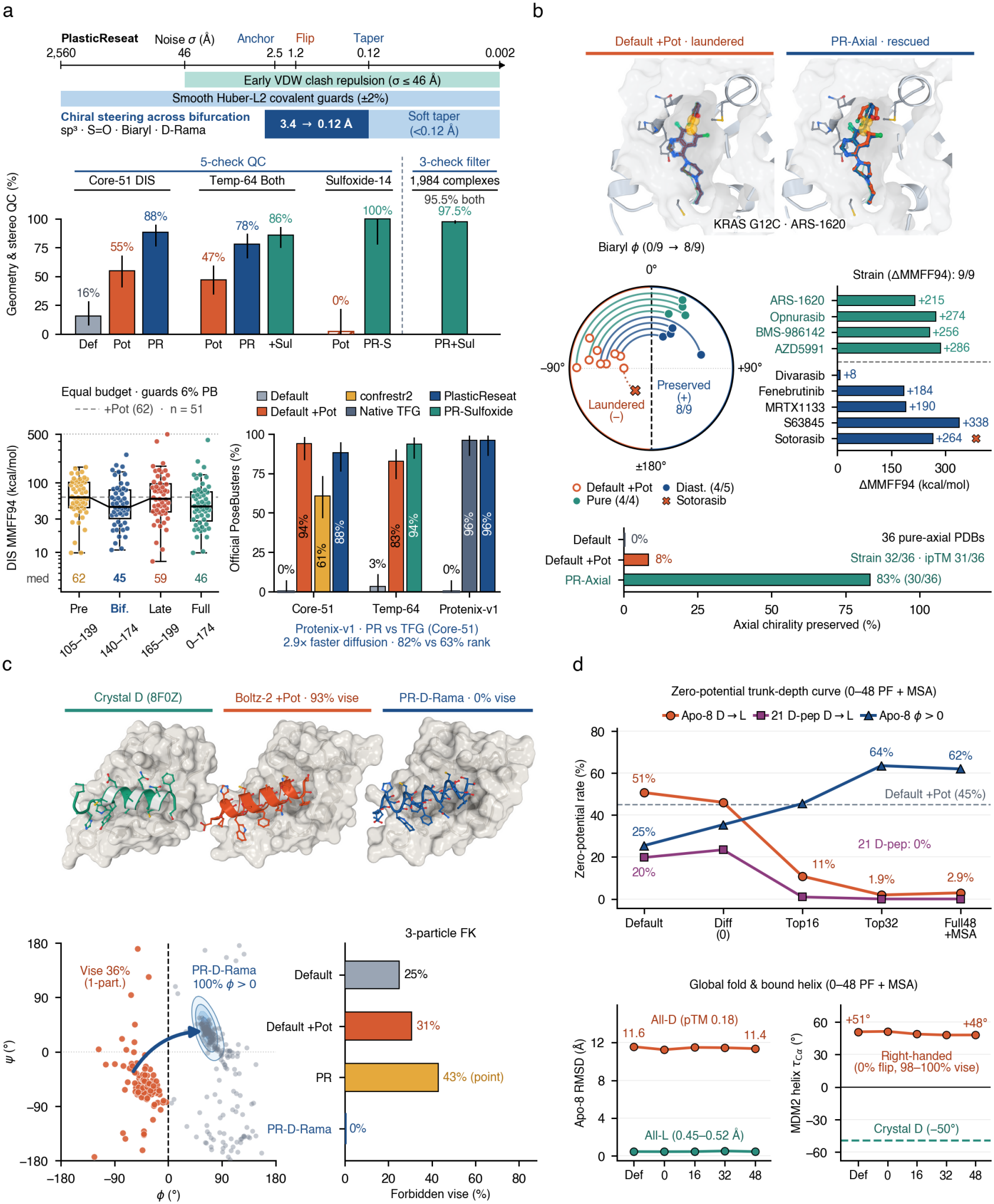
Inference-time rescue across four chirality motifs and full-trunk weight limits. **a**, PlasticReseat sampling schedule and rescue. Top strip, physical noise-scale schedule combining early clash repulsion, smooth Huber-L2 covalent guards, bifurcation-window chiral steering and soft tapering below 0.12 Å. Middle, five-criterion validity across Core-51 distomers, Temporal-64 and 14 sulfoxides, separated by a dashed line from three-criterion filtering on 1,984 training complexes, with 95% Wilson intervals. Bottom left, Core-51 equal-budget timing ablation across all 51 cliffs with shared smooth guards comparing pre-anchor, bifurcation, late and full-trajectory steering against default potentials (dashed line). Bottom right, joint pair-level PoseBusters validity across Core-51, Temporal-64 and Protenix-v1 Core-51. **b**, Atropisomers showing KRAS G12C–ARS-1620 structures at top, clinical biaryl dihedral wheel with sotorasib marked by a cross (retaining +264 kcal mol^−1^ residual strain despite axial flip, cross-marked at right) and differential strain ranking in the middle, and 36 pure-axial PDB complexes at bottom. **c**, D-peptides showing MDM2–8F0Z structures at top, single-sample Boltz-2 +Pot versus PR-D-Rama Ramachandran distributions at bottom left and matched three-particle forbidden-vise rates at bottom right. **d**, Unguided trunk-depth LoRA curve from 0 to 48 Pairformer layers plus MSA. Top, all-D apo flips, 21 D-peptide flips and apo positive-φ fraction versus default potentials (dashed line). Bottom, persistent global ceilings in all-D apo mirror RMSD alongside intact all-L folding at left, and MDM2 helical τ_Cα_ against crystal D ground truth at right; unguided small-molecule ligand validity appears in Extended Data Fig. 5c.

To separate steering timing from covalent guard design, we ran a five-arm equal-budget window-shift ablation across all 51 Core-51 cliffs, holding the smooth guards, early clash repulsion, seed and three-particle budget fixed while moving a 35-step strong chiral window across reverse diffusion (Fig. 4a and Extended Data Fig. 3). Smooth guards alone preserved joint PoseBusters validity on only 6% of pairs (3 of 51). Placing 35 strong chiral steps across the bifurcation interval (steps 140–174, σ = 3.38–0.115 Å) produced a sharp distomer-strain minimum at 44.8 kcal mol^−1^ with 90% joint PoseBusters validity and zero physical failures, matching full-trajectory PlasticReseat (45.6 kcal mol^−1^, 92% validity) using one-fifth the strong steering steps. Shifting the same 35-step budget before scaffold anchoring (steps 105–139; 61.7 kcal mol^−1^, 82% validity) or delaying it past basin freeze without tapering (steps 165–199; 58.7 kcal mol^−1^, triggering three physical PoseBusters failures) elevated distomer strain across both full and stereochemically matched pairs (Supplementary Table 2). Thus, steering across the bifurcation window is both necessary and sufficient, while tapering below 0.12 Å prevents late covalent distortion.

Across all 230 Core-51 and Temporal-64 complexes, PlasticReseat satisfied 100% of PoseBusters physical, planarity, internal-energy and 0.75 × van der Waals clash checks and improved validity across all seven target families (Fig. 4a, Extended Data Fig. 3d and Supplementary Table 2). Default Boltz-2 potentials passed looser PoseBusters checks on 94% of Core-51 pairs only by driving tetrahedral steering down to 0.002 Å, inflating mean distomer strain by 46 kcal mol^−1^ relative to PlasticReseat and dropping strict 20° bond-angle validity to 55%. By contrast, PlasticReseat preserved intact covalent geometry, reaching 88% joint PoseBusters validity and 84% joint five-criterion validity on Core-51 (88% on distomers) while cutting median strain 28% from 62 to 45 kcal mol^−1^. It outperformed all six unsteered models (Fig. 1b), passed 97.5% of the 1,984-complex training pool under three-criterion filtering and reached 94% joint PoseBusters validity on Temporal-64 (97% complex-level versus 88% for default potentials). Rigid conformer restraints via confrestr2^23^ stalled at 61% joint validity on Core-51 because internal locking drove 35% of distomers into protein clashes and erased cliff ranking (47%). Parameterized solely by noise scale σ on Protenix-v1, PlasticReseat matched native TFG at 96% joint PoseBusters validity (49 of 51, up from 0% unsteered) while running 2.9-fold faster in diffusion with threefold fewer pocket ejections and lifting bond-angle cliff ranking from 63% to 82% (Fig. 4a).

Twenty human dual-stereoisomer PDB co-crystal pairs (40 non-covalent structures across 18 targets) clarified both the structural reach of PlasticReseat and the physical meaning of elevated distomer strain (Supplementary Table 3). Because frozen-heavy-atom MMFF94 energies include a ∼20–40 kcal mol^−1^ bond-length offset relative to force-field equilibrium bond lengths, experimental crystal eutomers and distomers share nearly identical baselines (35.9 versus 40.5 kcal mol^−1^, paired median difference +0.5 kcal mol^−1^) that cancel in differential enantiomer comparisons. Co-folded strictly from SMILES, PlasticReseat recovered 73% (8 of 11) of conserved-scaffold distomer poses (< 2.0 Å shift) within 2.0 Å RMSD at 34 kcal mol^−1^ median strain, compared with 27% unsteered recovery and zero of 20 unsteered joint validity (Supplementary Table 3). On the nine pairs whose crystal distomer reorients by ≥ 2.0 Å, pre-chiral anchoring near 2.5 Å pinned six of nine distomers onto the shared scaffold, giving 33% pose recovery across all arms. PlasticReseat thus restores stereochemical fidelity and conserved-scaffold poses while converting blocked large-angle reorientations into a fixed-scaffold *in silico* steric-frustration probe rather than an induced-fit pose predictor.

Refolding the 30 target-preserving BoltzGen-1 designs with PlasticReseat preserved backbone self-consistency (1.54 versus 1.60 Å) and eliminated single-hand collapse on all 22 tertiary-carbon designs (Fig. 1d, Supplementary Table 2 and Supplementary Data 1). Valid refolding further revealed that nine of 30 target-preserving sequences drove unsteered Boltz-2 to flip the target ligand into its mirror, diagnosing inverted pocket preference during refolding; local stereocenter angle strain flagged eight of those nine sequences and matched 17 of 21 target-consistent pockets for 83% overall concordance.

Motif-specific extensions generalized the same sampling window to pyramidal sulfoxides, biaryl atropisomers and clinical D-peptides (Fig. 4a–c, Supplementary Tables 2 and 3 and Supplementary Data 1). PlasticReseat-Sulfoxide masked corrupted legacy-CIP sulfur restraints and applied singularity-free oriented pyramid-volume gradients. It rescued all 14 sulfoxide complexes from 0% to 100%, reversed prospective strain ranking from zero of five to four of five and lifted Temporal-64 five-criterion validity to 86% versus 16% for RF3. PlasticReseat-Axial automatically detected hindered biaryl axes from reference geometry and applied circular four-dihedral torque. It rescued eight of nine clinical atropisomers (all four pure-axial drugs, with 9/9 differential strain ranking) and lifted joint preservation across 36 pure-axial PDB complexes tenfold from 8% to 83% (30 of 36), restoring strain ranking on 32 of 36 and ipTM ranking on 31 of 36 (Fig. 4b). For the 21 clinical D-peptides, point-only PlasticReseat worsened the Ramachandran vise to 43%. Adding a circular mirror-Ramachandran backbone potential (PlasticReseat-D-Rama) kept zero D-to-L flips, lifted positive φ from 69% to 100% across all 315 interior residues, eliminated the forbidden vise from 31% under matched three-particle default potentials to 0% and nearly halved steric clashes (Fig. 4c).

Because PlasticReseat operates at inference time, a natural question is whether post-hoc fine-tuning can instead remove chiral bias directly from the pretrained weights. To test this boundary without inference potentials, we ran a diagnostic low-rank adaptation (LoRA) sweep across four Boltz-2 depths (Fig. 4d). From the 1,935 valid PlasticReseat complexes, we scaled rank-16 adapters paired with a permutation-invariant, reflection-antisymmetric chiral conditioner across diffusion-only (Diff-LoRA), top-16 Pairformer (Top16-LoRA) with 50% mirror reflection, top-32 Pairformer (Top32-LoRA) and all 48 Pairformer layers plus the MSA module and input embedder (FullTrunk-LoRA), adding mirror-folding monomer replay and covalent-distance supervision in the deeper two stages (Methods). Without inference potentials, all four models kept native all-L folding intact (0.45–0.52 Å), while local stereochemistry proved highly plastic. All-D apo D-to-L flips fell from 51% to 1.9–2.9% (0.0% median), positive φ rose from 25% to 62–64% (surpassing default potentials at 45%) and flips across all 21 clinical D-peptides dropped from 20% to 0.0% median, leaving 19 of 21 flip-free and rescuing D-VEGF to 96–98% positive φ.

Yet three global barriers held even at FullTrunk-LoRA (Fig. 4d and Extended Data Fig. 5). All-D apo mirror RMSD stayed flat at 11.4 Å (pTM 0.18), and MDM2-bound D-helices stayed right-handed at +48° against the crystal −50° with inverted ipTM (0.64 versus 0.72). On small molecules, covalent-distance supervision cut Core-51 distomer strain 14-fold (1,418 to 104 kcal mol^−1^) and lifted physical PoseBusters validity to 49–56%. Nevertheless, unguided joint PoseBusters validity with preserved stereochemistry on the same conformer stalled at 4% on Core-51 and 5% on Temporal-64, versus 88% and 94% for PlasticReseat. These depth probes thus clarify why MirrorBind relies on bifurcation-window sampling rather than post-hoc weight fine-tuning to guarantee valid 3D stereochemistry across current foundation models.

### Multi-chiral 2^*k*^ pinpointing, calibrated potency and clinical translation

Fixing 3D structure solves only half the workflow, because Boltz-2’s affinity head remains nearly blind to stereochemistry and re-launders ligands during unsteered Stage-2 re-diffusion. MirrorBind closes this gap with two complementary readouts (Fig. 5): training-free steric frustration for isomer ranking, using differential MMFF94 strain (ΔMMFF94) on enantiomer and atropisomer pairs (where mirror gas-phase bond lengths cancel the frozen-heavy-atom baseline) and bond-angle strain across multi-chiral diastereomers whose equilibrium bond lengths differ; and MirrorBind-Aff for calibrated potency, pairing steered Stage-1 coordinates with a lightweight *SE*(3) pocket-and-strain head and chiral-gated affinity adapter (Methods).

**Fig. 5.**
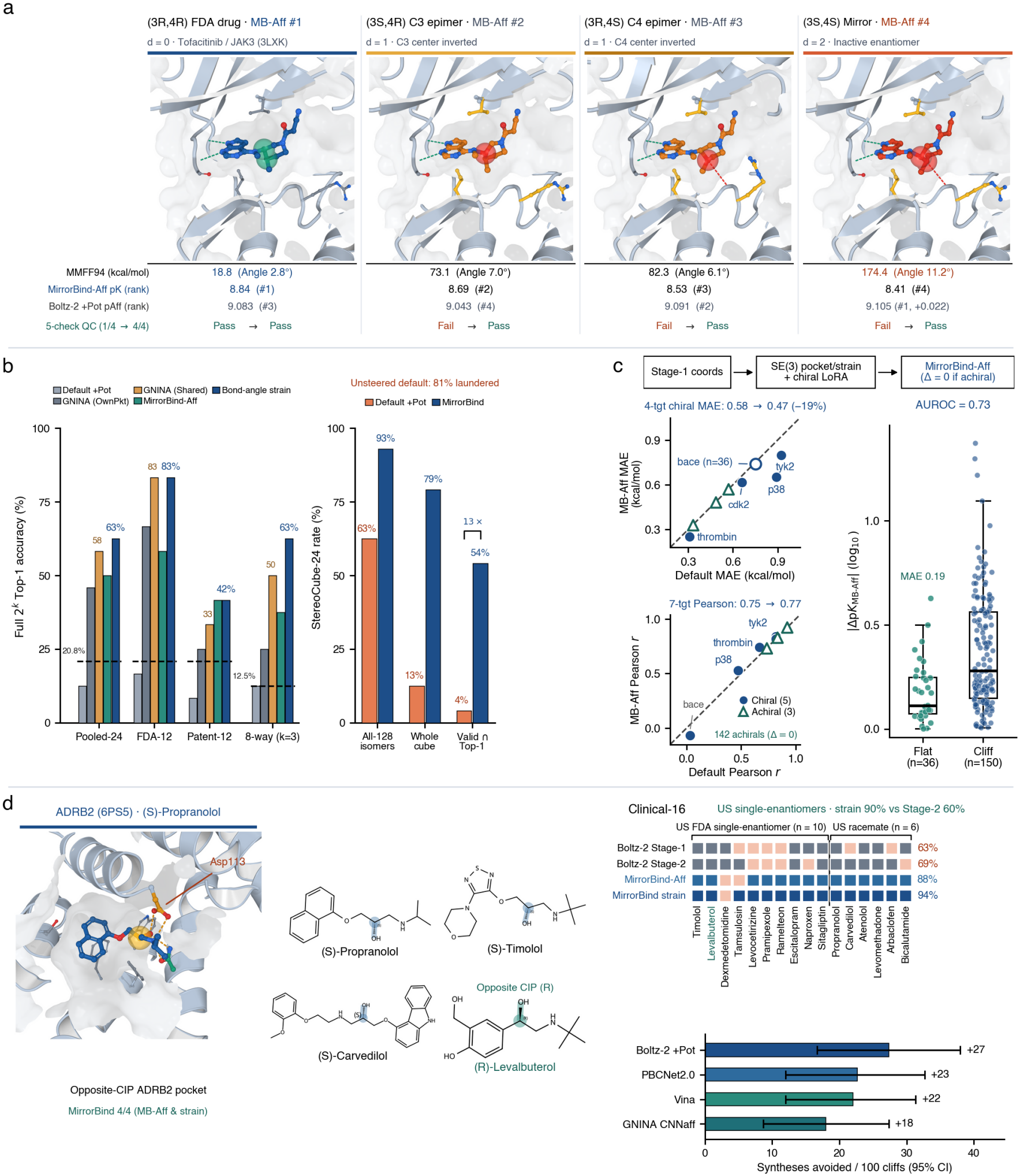
Multi-chiral 2^*k*^ stereoisomer pinpointing, calibrated potency and clinical translation. **a**, Close-up JAK3 pocket ladder (PDB 3LXK) for (*3R,4R*)-tofacitinib and its three stereoisomers at Hamming distances 0, 1 and 2 with C3 and C4 marked, showing frozen-heavy-atom MMFF94 strain, bond-angle RMSD, MirrorBind-Aff pK, Boltz-2 pAff and PlasticReseat validity beneath. **b**, Left, StereoCube-24 top-1 accuracy across all 24 series, 12 FDA drugs, 12 patent series and eight eight-way cubes relative to random chance (dashed lines). Right, validity across 128 isomers, whole-cube all-2^*k*^ validity and joint whole-cube validity plus top-1 pinpointing. **c**, Top, MirrorBind-Aff architecture flow from steered Stage-1 coordinates through the *SE*(3) pocket-and-strain head and chiral-gated LoRA. Left, unseen FEP+ calibration across eight targets and 199 ligands showing within-series chiral centered MAE across all five chiral targets (four responsive targets highlighted in header; open circle marks zero-signal BACE, −7% across all 57 chiral ligands) and full-series Pearson correlation alongside three achiral series pinned on *y* = *x* (triangles). Right, MirrorBind-Aff separation of 36 flat controls from 150 cliffs. **d**, Left and center, ADRB2 pocket (PDB 6PS5) and four opposite-CIP ADRB2 drugs. Top right, 16-drug clinical matrix split between ten US FDA pure single-enantiomer drugs and six racemate-marketed drugs. Bottom right, syntheses avoided per 100 ChiralBench-150 cliffs relative to four comparators with 95% bootstrap intervals.

FDA-approved (*3R,4R*)-tofacitinib bound to JAK3 (0.38 Å Cα and 0.87 Å ligand RMSD to crystal 3LXK) illustrates this mechanism inside a single pocket (Fig. 5a). Frozen-heavy-atom strain climbs monotonically from 18.8 kcal mol^−1^ for the approved drug through 73.1 and 82.3 kcal mol^−1^ for both epimers to 174.4 kcal mol^−1^ for the inactive (*3S,4S*) mirror. Allowing 0.10 Å tethered heavy-atom minimization relaxes crystal 3LXK and (*3R,4R*)-tofacitinib to 8.0 and 8.8 kcal mol^−1^ while preserving the climb across both epimers (22.8–25.6 kcal mol^−1^) and the mirror (59.3 kcal mol^−1^). MirrorBind-Aff separates all four monotonically from 8.84 to 8.41, whereas default Boltz-2 stays flat within seed noise and ranks the inactive mirror first (9.105 versus 9.083, +0.022). PlasticReseat renders all four isomers valid.

To evaluate stereoisomer selection systematically beyond 50%-chance pairs, we built StereoCube-24 by enumerating all 2^*k*^ stereoisomers of 24 multi-chiral drugs (16 four-way and 8 eight-way series, 128 isomers total, 20.8% random top-1 chance). The benchmark splits evenly between 12 FDA-approved drugs or active metabolites and 12 unseen Temporal-140 patent series, each pairing a wet-lab proven activity cliff (≥ 20-fold) with 2^*k*^ − 2 enumerated stereoisomers. Default Boltz-2 laundered 81% of trajectories and collapsed 10 of 24 cubes onto one hand, leaving all six native Boltz-2 scores at 12.5–20.8% chance (Fig. 5b, Supplementary Table 2 and Supplementary Data 1).

Across these full 2^*k*^ series, bond-angle strain ranked first overall, pinpointing 15 of 24 active stereoisomers (62.5%), including 10 of 12 FDA drugs, 5 of 12 patent series and 5 of 8 eight-way cubes (fivefold above chance). This outperformed steered Boltz-2 by 12 wins to zero and edged shared-pocket GNINA CNN affinity (14 of 24 overall: 10 of 12 FDA, 4 of 12 patents and 4 of 8 eight-way) and Vina (13 of 24). MirrorBind-Aff reached 12 of 24 top-1 (50%, top-2 67%) and matched bond-angle strain and Vina at 9 of 12 on the wet-lab patent pairs versus 4 of 12 for shared-pocket GNINA CNN affinity. Concurrently, PlasticReseat raised all-isomer validity from 63% to 93%, boosted whole-cube all-2^*k*^ validity 6.3-fold (13% to 79%) and lifted joint whole-cube validity plus top-1 pinpointing 13-fold from 4% to 54% (13 of 24 with strain; 11 of 24 with MirrorBind-Aff; Fig. 5b).

Translating steric frustration into calibrated quantitative potency required passing stereochemically intact Stage-1 coordinates directly into the affinity branch (Fig. 5c). Bypassing Boltz-2’s unsteered Stage-2 re-diffusion ran tenfold faster and lifted five-seed accuracy on Temporal-64 from 44% to 58%. Because fine-tuning the *O*(3)-invariant affinity trunk alone stalled at 52% on ChiralBench-150, MirrorBind-Aff acts as a lightweight potency calibration layer coupling a chiral-gated top-layer affinity adapter with a frozen permutation-invariant *SE*(3) pocket-and-strain head that is hard-gated to zero on achiral ligands. On unseen FEP+ benchmarks^31^ spanning 199 ligands across eight targets, all 142 ligands without assigned stereocenters showed exact zero shift, pinning all three achiral series on *y* = *x*. Excluding BACE, where baseline Boltz-2 shows no rank correlation, seven-target mean Pearson correlation rose from 0.752 to 0.774 and centered MAE improved from 0.525 to 0.504 kcal mol^−1^ (Supplementary Data 1). Across chiral ligands alone, centered MAE fell by 7% over all 57 chiral ligands (including 36 on BACE) and by 19% (0.582 to 0.469 kcal mol^−1^) across the 21 ligands in the four responsive chiral targets (Supplementary Table 2). On ChiralBench-150, MirrorBind-Aff separated cliffs from flat controls at AUROC 0.73 with 0.19 log-unit flat-control MAE, while on unseen Temporal-64 patents training-free physical scoring led directional ranking at 73% as MirrorBind-Aff delivered zero-drift continuous calibration (Extended Data Fig. 1c).

Clinical single-enantiomer drugs confirm the practical payoff of this two-part workflow (Fig. 5d and Supplementary Tables 2 and 3). Across 16 reversible, configurationally stable clinical drugs disjoint from ChiralBench-150 and our training set, MirrorBind strain identified 15 of 16 eutomers (94%), MirrorBind-Aff identified 14 of 16 (88%) and PlasticReseat raised joint validity from 63% to 88%. On the ten US FDA drugs marketed strictly as pure single enantiomers, MirrorBind strain reached 90% and MirrorBind-Aff 80%, versus 60% for default Boltz-2. Inside one ADRB2 pocket (PDB 6PS5), both readouts recognized all four clinical ligands—(*S*)-propranolol, (*S*)-timolol, (*S*)-carvedilol and opposite-CIP (*R*)-levalbuterol—independently of CIP labels. Across ChiralBench-150, strain prioritization avoided 18 to 27 wasted stereoselective syntheses per 100 cliffs relative to Boltz-2, PBCNet2.0, Vina and GNINA, while on the balanced 102-pair Core-51 plus Matched-51 cohort low strain cleared the bottom 37% of leads (38 of 102) for racemate-first screening at 71% negative predictive value.

## Discussion

Current all-atom biomolecular foundation models excel at reproducing biological structures archived in the Protein Data Bank, yet our six-architecture evaluation reveals a fundamental tension between biological statistical shortcuts and three-dimensional physical symmetry. Because natural proteins are composed almost exclusively of L-amino acids and right-handed α-helices, absorbing biological handedness into trunk and diffusion weights is an efficient inductive shortcut for standard L-protein folding. That shortcut turns into a systematic blind spot whenever models must reason about stereoisomers outside canonical L-protein statistics. Our cross-scale benchmarks also clarify what the experiments establish directly across regimes. On all-D proteins and D-peptides, exact whole-system mirror reflection preserves every interatomic distance, so full D-to-L reversion in Boltz-2, severe confidence drops in OpenFold3 and Protenix-v1 and receptor collapse in RF3 directly isolate a strong learned preference for native biological handedness over mirror parity. On small-molecule complexes, where the active eutomer itself may be either (*R*) or (*S*), chiral laundering instead arises from an interaction between chirality-blind trunks that pre-lock first-shell L-pocket rotamers from step 0 and unsteered reverse diffusion that anchors achiral scaffolds near 2.5 Å before steric caging forces inversion near 1.2 Å. Layered atop these learned geometric priors are implementation-level artifacts such as legacy CIP sulfur perception and atom-order-dependent SMILES tags, showing why stereochemical auditing must examine both learned representations and upstream parsers.

This mechanistic picture unites the components of MirrorBind into a single two-stage workflow rather than disconnected patches. Once a chirality-blind trunk fixes first-shell pocket geometry before reverse diffusion begins, stereochemical structure generation and downstream affinity prediction fail for coupled yet distinct reasons. During generation, intervening directly inside the 2.5 to 1.2 Å bifurcation window via PlasticReseat lets the ligand relax and reseat before late bond-angle locking, restoring physically valid stereochemistry across architectures, four chiral motifs and *de novo* refolding without modifying pretrained weights. Downstream, preserving stereochemistry in Stage-1 structures converts pocket mismatch into fixed-scaffold steric strain, giving a parameter-free physical signal that ranks enantiomers, atropisomers and full 2^*k*^ drug series, while MirrorBind-Aff translates those intact Stage-1 geometries into calibrated quantitative potency without perturbing achiral chemistry. Our diagnostic 0-to-48-layer LoRA sweep acts as the boundary probe connecting these two stages: scaling low-rank adaptation across all 48 Pairformer layers, the MSA module and the input embedder suppresses unguided D-to-L flips to 0% median across mirror-image proteins and all 21 clinical D-peptides without harming native L-protein folding, yet leaves global tertiary mirror folds, receptor-locked MDM2 helices and unguided tight-pocket ligand validity stubbornly intact. Local stereochemistry is therefore readily retrainable in pretrained weights, whereas global handedness priors remain deeply entrenched, explaining why inference-time control is indispensable today.

At the same time, these low-rank adaptation experiments leave important architectural and training questions open for next-generation foundation models. Because our depth sweep tested rank-16 adapters trained on 1,935 protein–ligand complexes and 419 mirror-replayed monomers, it establishes a practical ceiling for post-hoc low-rank adaptation rather than proving that training from scratch is the only possible route to parity equivariance. Whether large-scale, full-parameter continual pretraining with balanced mirror data can reorganize global folding attractors forged across hundreds of thousands of L-protein structures without degrading native L-protein accuracy remains an open empirical question. Equally important is the interplay between data symmetry and geometric architecture. RF3 already incorporates per-step tetrahedral gradients and 2% mirror augmentation yet still fails across all four scales, showing that sparse augmentation is insufficient. Conversely, raising whole-system reflection to 50% across coordinates, reference conformers and conditioning on a chirality-blind trunk may still force networks to split capacity across duplicate L- and D-world representations unless paired with explicitly parity-aware, reflection-antisymmetric descriptors such as learned handed frames^32^. Whichever combination of symmetric pretraining, large-scale continual training and equivariant architecture proves most effective, future model releases should be audited routinely on exact mirror-world parity, *de novo* stereocenter fidelity and full 2^*k*^ isomer selection alongside standard pose-accuracy benchmarks^30,33,34^.

Positioning these findings alongside concurrent work highlights a broader principle for physically grounded generative modeling. Recent inference-time guidance, hard-projection and few-step co-folding methods substantially improve local tetrahedral geometry during generation^13,22–26,35^. Yet our head-to-head comparisons with rigid conformer locking and human dual-stereoisomer co-crystals expose a key trade-off: holding a distomer rigid inside a pre-locked pocket drives intermolecular protein clashes while masking the internal steric frustration that tracks experimental potency cliffs^1,36,37^. Across the wider biomolecular landscape, independent audits have begun documenting modality-specific stereochemical failures, including AlphaFold 3 collapse on D-peptides^21^, geometric distortions in carbohydrates and cyclic peptides^38,39^, weak stereoselectivity on covalent probes^40^, insensitivity to pocket perturbations^41^ and fragility in string encoders, sequence builders and decoupled affinity pathways^11,12,42,43^. By tying small-molecule laundering directly to a shared reverse-diffusion bifurcation mechanism, MirrorBind complements dedicated heterochiral design pipelines^5,7,44^, enantioselective experimental screening^45^ and relative free-energy calculators^16,31^ with a single σ-portable framework that transfers cleanly across architectures and motifs.

Remaining physical frontiers are clear. Capturing extreme large-angle ligand reorientations, cooperative pocket side-chain plasticity and reactive covalent or cofactor-bridged stereochemistry will require coupling stereochemical guidance with broader conformational exploration and explicit receptor flexibility. Even within today’s frozen architectures, however, MirrorBind provides an immediate, drop-in upgrade: PlasticReseat restores physically valid four-motif generation and *de novo* refolding, steric strain provides parameter-free stereoisomer selection across full 2^*k*^ drug series, and MirrorBind-Aff adds zero-drift potency calibration. Together, these advances turn 3D stereochemical fidelity from a hidden failure mode into a measurable, controllable axis for stereoselective drug discovery, *de novo* binder engineering and heterochiral therapeutics.

## Methods

### Benchmark curation and leakage controls

All stereoisomer pairs were curated programmatically from the December 2026 release of BindingDB, ChEMBL 37 and RCSB PDB using modern IUPAC-2013 RDKit CIP perception and strict InChIKey verification (Supplementary Table 1). Every pair required the same UniProt target, identical assay type and document across *K*_*i*_, *K*_*d*_ or IC_50_ with exact qualifiers, no unassigned stereocenters or double-bond ambiguity, an identical flat molecular graph without chirality and distinct 27-character InChIKeys.

ChiralBench-150 contains 150 single-center enantiomer cliffs with ≥ 50-fold potency ratio across 115 human targets, 90% absent from the PDB chemical dictionary, paired with 36 matched flat controls at ≤ 1.8-fold across 123 targets total; Core-51 forms its 51-pair anchor cohort across seven target families: GPCR, kinase, protease, nuclear receptor, enzyme, transporter and protein–protein interaction. A matched 51-pair flat control set spanning 1.13–1.60-fold ratios, 44 in exact Core-51 pockets, neutralized 14-feature two-dimensional discrimination at AUROC 0.47 and unbound stereocenter solvent accessibility at AUROC 0.50. Fifty additional multi-chiral cliffs at ≥ 100-fold across 40 targets split evenly into multi-center enantiomers and single-center epimers.

To prevent target, sequence or scaffold leakage between training and prospective evaluation, all targets, sequences, Murcko scaffolds and ligands from the legacy cohorts were excluded first. Temporal-140 comprises 140 pairs from 2024–2026 BindingDB patent records across 23 unseen targets with zero hits in Boltz-2’s 45,227-entry PDB chemical dictionary and no pre-2024 bioactivity overlap. Its ≥ 20-fold stratum defines Temporal-64, comprising 32 enantiomers and 32 epimers: 27 from 2024, 25 from 2025 and 12 from 2026. Excluding all Temporal-140 targets and scaffolds left 992 training pairs totaling 1,984 complexes across 301 targets spanning five continuous potency bins.

Cross-scale and structural cohorts comprised five datasets. First, axial benchmarks paired nine clinical Class-3 biaryl atropisomers (four pure-axial drugs with no sp^3^ centers and five atropdiastereomers, evaluated non-covalently) with 36 pure-axial PDB complexes constructed as single-conformer native and z-mirrored dictionary pairs passing opposite-sign isoenergetic checks. Second, the pyramidal chiral sulfoxide cohort spanned 16 inputs: seven matched receptor–ligand pairs (all five Temporal-140 sulfoxides plus two diverse-target training sulfoxides) and the clinical drugs omeprazole and armodafinil. Third, the polymer cohort comprised 21 high-resolution heterochiral PDB D-peptide complexes at ≤ 3.0 Å spanning nine receptor families, totaling 353 model D-residues, 340 crystal D-residues and 315 interior Ramachandran residues. Fourth, mirror-world parity tested eight single-domain apo folds covering 546 chiral residues plus 20 Core-51 2 × 2 holo complexes. Fifth, the dual-crystal benchmark assembled 20 crystal-verified human dual-stereoisomer PDB co-crystal pairs, totaling 40 non-covalent structures at 1.39–2.68 Å resolution across 18 targets with pocket Cα RMSD ≤ 0.60 Å, stratified into 11 conserved-scaffold pairs below 2.0 Å and nine reoriented pairs at ≥ 2.0 Å and co-folded strictly from canonical isomeric SMILES. StereoCube-24 enumerated all 2^*k*^ isomers of 24 non-covalent, non-sulfoxide multi-chiral drugs (16 four-way and eight eight-way series, 128 isomers total), split between 12 FDA drugs or active metabolites and 12 Temporal-140 patent series disjoint from training targets and scaffolds; each patent series pairs two wet-lab measured stereoisomers with 2^*k*^ − 2 unmeasured enumerated decoys, complemented by direct pairwise evaluation on the 12 measured pairs (Supplementary Data 1). The 16 clinical drugs were obtained by excluding seven pharmacologically confounded drugs (racemizing, metabolically inverted or covalent) and one ChiralBench-150 overlap (rivaroxaban) from 24 clinical candidates before scoring, leaving ten US FDA drugs marketed strictly as pure single enantiomers and six racemate-marketed drugs with established eutomer cliffs.

### Open-source models and inference settings

To ensure a uniform, reproducible evaluation spanning diagnosis, runtime sampler hooks and weight-level ablation under permissive MIT, Apache-2.0 or BSD-3-Clause licenses, we evaluated Boltz-2, BoltzGen-1, OpenFold3, Protenix-v1, Chai-1 and RoseTTAFold 3, excluding non-commercial AlphaFold 3 weights (independent D-peptide analyses of AlphaFold 3 appear in ref. 21) and proprietary Protenix-v2 weights. Public open-source checkpoints were run with standard protocols: Boltz-2 v2.2.1 with 200 steps and 3 recycles; OpenFold3 v0.5.1 with templates disabled; Protenix-v1 v2.0.0 running the official Apache-2.0 v1 checkpoint with 200 steps, 10 recycles and templates disabled, where native guidance refers to its official Training-Free Guidance module with tetrahedral stereochemistry enabled; Chai-1 v0.6.1 with 5 diffusion samples and archived single-sample alignment, 3 recycles, 200 steps, ESM2 embeddings enabled and templates disabled; BoltzGen-1 v0.3.2 with 500 dilated steps under its single-sequence design protocol; and RoseTTAFold 3 rc-foundry v1.0.0 with 3 samples, 10 recycles and 50 steps using exact row-chunked pair attention to fold 262–326-residue all-D holo receptors within 24 GB GPU memory. Comparator tools comprised full conformer restraints via confrestr2^23^, PBCNet2.0 verified on ALDH1B1 with bidirectional antisymmetrization, Nesso-1 v1.0.0 and GNINA v1.3.3 at exhaustiveness 12 over three seeds from exact z-mirrored starting conformers, evaluated in own-pocket and blind top-ipTM shared-pocket modes on StereoCube-24. Unified Core-51 six-model comparisons aligned single-sample runs for Boltz-2, BoltzGen-1, OpenFold3, Protenix-v1 and Chai-1 with RF3 top-1, while archiving multi-sample sensitivity (BoltzGen-1 three-sample majority vote at 80% laundering; Chai-1 five-sample top-1 at 61%) in Supplementary Table 2. Same-GPU Core-51 runtimes were measured sequentially on one NVIDIA GeForce RTX 3090 GPU with CUDA synchronization (Supplementary Table 1). Identical ColabFold UniRef30 alignments were supplied across paired stereoisomers, mirror systems and mutagenesis arms, following AlphaFold2 structural conventions^46^.

### Steric-frustration scoring, ChiralDrift and structural validity

To eliminate gas-phase conformer noise between enantiomers, reference ETKDGv3/MMFF94 geometries were keyed by canonical flat SMILES for enantiomers so both hands share identical gas-phase reference energy, and by canonical 3D-reflected diastereomer-equivalence keys for multi-chiral series so mirror enantiomers share reference energy while distinct diastereomers retain their true equilibrium geometry. Frozen-heavy-atom MMFF94 internal energy was computed after hydrogen-only relaxation relative to gas-phase reference and capped at 500 kcal mol^−1^ in summary plots, with unclipped values verified identically. Because small ∼0.03 Å heavy-atom bond-length differences between crystal or predicted coordinates and MMFF94 equilibrium lengths contribute a ∼20–40 kcal mol^−1^ bond-stretch offset (verified by 0.10 Å harmonic position-tethered MMFF94 minimization on crystal 3LXK and predicted tofacitinib stereoisomers), MirrorBind uses differential ΔMMFF94 on enantiomer and biaryl pairs, where exact mirror baselines cancel, and pure whole-ligand bond-angle RMSD on multi-chiral diastereomer cubes, alongside local stereocenter angle RMSD and normalized signed tetrahedral volume *V*_tet_ in Supplementary Data 1.

For an anonymous stereoisomer pair *A* and *B*, single-model ChiralDrift measures the difference in stereochemical retention between *A* and *B*: +1 when only *B* loses its specified configuration, −1 when only *A* loses it and 0 when tied, averaged across native diffusion samples per architecture and summed across centers on multi-chiral epimers. Cross-model consensus sums these anonymous scores without viewing activity labels and abstains on exact ties, with both native-sample and single-sample Core-51 tallies reported in Supplementary Table 2. Five-criterion geometric and stereochemical validity required simultaneous satisfaction of maximum bond-length error ≤ 25%, maximum bond-angle error ≤ 20°, minimum intramolecular heavy-atom distance ≥ 1.05 Å, minimum protein–ligand distance ≥ 1.80 Å and 100% retention of all specified stereocenters or biaryl axes. PoseBusters v0.6.5^30^ was run across Core-51, Temporal-64, *de novo* refolded complexes and dual-stereoisomer co-crystals, requiring simultaneous satisfaction on the same output conformer of all physical, planarity, internal-energy ratio ≤ 100, protein-clash (≥ 0.75 × sum of van der Waals radii and ≤ 7.5% volume overlap) and reference-verified stereochemical checks.

### Reverse-diffusion hooks, side-chain dynamics, frustration channels and mutagenesis

Runtime hooks on the diffusion samplers of Boltz-2, OpenFold3 and Protenix-v1 logged clean denoiser estimates, noisy coordinates, signed *V*_tet_, pocket RMSD, first-shell side-chain χ_1_ / χ_2_ torsions within 5.6 Å and potential activation states at every step without altering model outputs. Anchor lock-in σ_anchor_ marked permanent entry below 2 Å pocket RMSD, chiral flip σ_flip_ marked the last sign crossing into the inverted basin, late collapse σ^*^ marked permanent sign crossing of raw pre-guidance predictions, and first-shell side-chain lock-in marked permanent convergence below 1.0 Å side-chain RMSD and 15° median |Δχ_1_| relative to each stream’s final structure, with rotamer conservation defined as |Δχ_1_| ≤ 60°. Three-regime frustration partitioning compared unsteered sampling, default potentials and full conformer restraints^23^ across 25 matched cliffs using standardized positive-excess channel shares across five normalization models. Six-arm virtual mutagenesis across ten targets (wild type, distal 6–13 Å, opposite-hemisphere alanine 4.3–5.6 Å, conservative single-wall trim, single-wall alanine and double-wall alanine) ran with identical wild-type alignments across three steered and eight unsteered replicates.

### Training-free PlasticReseat sampling across architectures

On Boltz-2, all four PlasticReseat variants operate via runtime sampler interception with three Feynman–Kac particles and unchanged weights. Base PlasticReseat replaces default L1 geometry restraints with smooth Huber-capped L2 bond and angle guards at ± 2% slack, enables smooth L2 clash repulsion early at step 100, and steers tetrahedral centers across the bifurcation window before tapering smoothly below 0.12 Å into a gentle relapse-only guard; the identical protocol refolded all 30 target-preserving BoltzGen-1 designs over three seeds. For the 510-complex Core-51 five-arm equal-budget window-shift ablation, smooth covalent guards, early clash repulsion, seed and three-particle budgets were held strictly fixed while varying only chiral steering across five schedules: guards-only with 0 chiral steps; pre-anchor across steps 105–139, σ = 34.7–3.66 Å, plus soft guard over steps 175–199; bifurcation across steps 140–174, σ = 3.38–0.115 Å, plus soft guard over steps 175–199; post-freeze late across steps 165–199, σ = 0.333–0.002 Å; and full-trajectory reference across steps 0–174 plus soft guard over steps 175–199. PlasticReseat-Sulfoxide identifies pyramidal three-coordinate sulfur centers from input features, masks legacy-CIP sulfur constraints and applies singularity-free oriented pyramid-volume gradients. PlasticReseat-Axial detects hindered biaryl axes from reference geometry and distributes flat-bottom circular torque across all four ortho-ring dihedrals with an allowed 40–140° window. PlasticReseat-D-Rama identifies polymer D-amino acids from negative reference Cα volume and applies a circular flat-bottom backbone φ potential spanning +25° to +165° across the bifurcation window. On Protenix-v1, PlasticReseat was parameterized strictly by physical noise scale σ in Ångströms: smooth clash repulsion for σ ≤ 8.0 Å, Huber-capped covalent guards at ± 2% slack and signed-volume tetrahedral steering for 0.12 ≤ σ ≤ 10.0 Å, and a cosine taper below 0.12 Å with no hard projections.

### MirrorBind-Aff and trunk-depth LoRA ablations

MirrorBind-Aff architecture and hyperparameters were fixed before training and frozen prior to prospective evaluation. The model pairs rank-8 LoRA adapters in the top two layers of Boltz-2’s affinity pairformers and output heads, hard-gated to exact zero on achiral ligands, with a permutation-invariant all-center *SE*(3) pocket-frame and monotonic strain head. To offset the training corpus’s 4.6:1 enantiomer-to-epimer ratio using training statistics alone, epimers received 2.5-fold inverse-frequency weighting under target-disjoint nested 5-fold cross-validation, followed by single-pass evaluation on unseen benchmarks. Trained 5-fold weights passed rotational invariance, mirror sensitivity, atom and center permutation, exact achiral identity, antisymmetry and randomized-SMILES invariance checks.

Rank-16 trunk-depth LoRA ablations spanned four Boltz-2 depths using a permutation-invariant, reflection-antisymmetric Vandermonde chiral conditioner, 60% bifurcation-window noise oversampling over σ ∈ [0.08, 4.0] Å and signed tetrahedral hinge loss on ligand centers, extended to protein Cα from Top16-LoRA onward. Diff-LoRA with zero Pairformer layers and Top16-LoRA covering the top 16 layers with 50% whole-system mirror reflection and an L-protein folding anchor trained on dual NVIDIA H200 GPUs using the 1,935 training complexes passing three-criterion quality filtering: stereochemistry, bond lengths 0.90–2.30 Å and minimum protein–ligand distance ≥ 1.75 Å. Top32-LoRA covering the top 32 layers and FullTrunk-LoRA spanning all 48 Pairformer layers plus MSA, input embedder and diffusion conditioning trained under multi-GPU distributed data parallelism on NVIDIA H100/H200 clusters. These deeper stages added 1-hop and geminal 2-hop covalent-distance supervision with ligand-balanced MSE, two-step denoising consistency at probability 0.25, D-amino-acid token alignment under 50% mirror reflection, and 30% replay of 419 single-chain PDB monomers of 40–200 residues at ≤ 2.2 Å resolution, screened from 36,822 RCSB entries for < 30% sequence identity, zero shared 6-mers and zero UniProt, CATH or SCOP overlap with test targets. All four models preserved rotational and permutation invariance to < 10^−16^, exact 0.0 achiral mirror difference and nonzero enantiomer reflection sensitivity of 4.6 × 10^−4^ to 3.5 × 10^−3^, and were evaluated strictly without inference potentials across Core-51, Temporal-64, all eight apo folds and all 21 clinical D-peptides.

### Statistical analysis

All hypothesis tests operated at the independent experimental unit (stereoisomer pair, complex, target or cube) using two-sided exact nonparametric procedures unless noted: exact binomial tests against 50% chance, exact McNemar tests for paired binary outcomes, exact Fisher tests, exact Wilcoxon signed-rank tests with exact tie-adjusted sign-permutation distributions whenever ties occurred, Mann–Whitney *U* tests, Friedman and Kendall’s *W* permutation tests, Wilson 95% confidence intervals, 10,000-resample paired bootstraps, and 100,000-draw sign-flip permutation tests alongside exact exhaustive 2^21^ enumeration on the four responsive FEP+ chiral targets. On StereoCube-24, top-1 and top-2 right-tail *P* values used exact analytical Poisson-binomial convolution across cube sizes with conservative worst-rank tie breaking, and mean reciprocal rank *P* values used exact discrete null convolution. All exact two-sided *P* values, rank correlations and 95% confidence intervals are tabulated in Supplementary Table 2 and Supplementary Data 1. Small numeric differences across sections reflect predefined sampling protocols (single-sample versus three-sample medians, independent re-runs or residue-pooled versus complex-mean summaries), all explicitly annotated in Supplementary Table 2 and Supplementary Data 1.

## Data and code availability

All curated benchmark manifests, frozen evaluation protocols, per-complex and per-cube result archives, trained MirrorBind-Aff weights, PlasticReseat sampling modules, trajectory hooks and figure scripts are openly available under the MIT license at https://github.com/void-echo/MirrorBind.

## Extended Data and Supplementary Information Inventory

- **Extended Data Fig. 1** | Input-encoding, ligand-only reflection and prospective Temporal-140 patent robustness controls, including Nesso-1 patent SMILES randomization.
- **Extended Data Fig. 2** | Upstream OpenFold3 sequence-builder bug isolation, token-matched Boltz-2 all-D reflection and per-complex D-peptide profiles across 21 crystals.
- **Extended Data Fig. 3** | Causal bifurcation-window ablations covering five-arm Core-51 equal-budget window shift, rewind resampling and premature potential shutoff, alongside first-shell side-chain locking trajectories and per-family PlasticReseat rescue profiles.
- **Extended Data Fig. 4** | Complete ten-target six-arm virtual pocket mutagenesis atlas across steered strain and unsteered inversion replicates.
- **Extended Data Fig. 5** | Full-trunk LoRA depth ablation from 0 to 48 Pairformer layers plus MSA across all eight apo folds, all 21 clinical D-peptides and covalent-anchored small-molecule evaluations.
- **Supplementary Table 1** | Summary of benchmark cohorts, leakage controls, same-GPU runtimes, software versions and open-source checkpoint digests.
- **Supplementary Table 2** | Master table of exact two-sided statistical tests, rank correlations and 95% confidence intervals across all benchmarks, sampling ablations, cross-scale motifs, *de novo* designs, LoRA depths, StereoCube-24, FEP+ chiral subsets and clinical translation.
- **Supplementary Table 3** | Human dual-stereoisomer PDB co-crystal pairs, 16 reversible clinical drugs including ten US FDA pure single-enantiomer drugs, and the 16-input pyramidal sulfoxide CIP audit.
- **Supplementary Data 1** | Complete per-complex, per-cube (including 128 StereoCube-24 isomers and the 24-method leaderboard), per-target and cross-scale numerical records in MirrorBind_Supplementary_Data.xlsx.

