## Supplementary Information for "All-atom biomolecular foundation models learn biological handedness, not 3D chirality"

### Contents

#### Extended Data Figures



| | | |
|---|---|---|
| **1** | Controls for ligand encoding, reflection and prospective patents | 3 |
| **2** | Input stereochemistry and the geometry of D-peptides and mirror folds | 4 |
| **3** | Timing of chiral steering and first-shell side-chain locking | 5 |
| **4** | Complete ten-target six-arm virtual pocket mutagenesis atlas | 6 |
| **5** | Local stereochemistry and global folding across LoRA depths | 7 |



#### Supplementary Tables



| | | |
|---|---|---|
| **1** | Benchmark cohorts, leakage controls, runtimes and open-source checkpoints | 8 |
| **2** | Master table of exact statistical tests across all benchmarks and scales | 9–10 |
| **3** | Human dual-stereoisomer co-crystals, clinical drugs and pyramidal sulfoxide audit | 11–12 |



#### Supplementary Data 1

**MirrorBind_Supplementary_Data.xlsx**

The five worksheets provide complete per-complex, per-cube and per-target records. They include all 128 StereoCube-24 isomers and the 24-method leaderboard, 36 pure-axial PDB entries, 21 D-peptide complexes, 30 *de novo* designs, frustration normalization and FEP+ measurements.

#### Extended Data Fig. 1

### Controls for ligand encoding, reflection and prospective patents

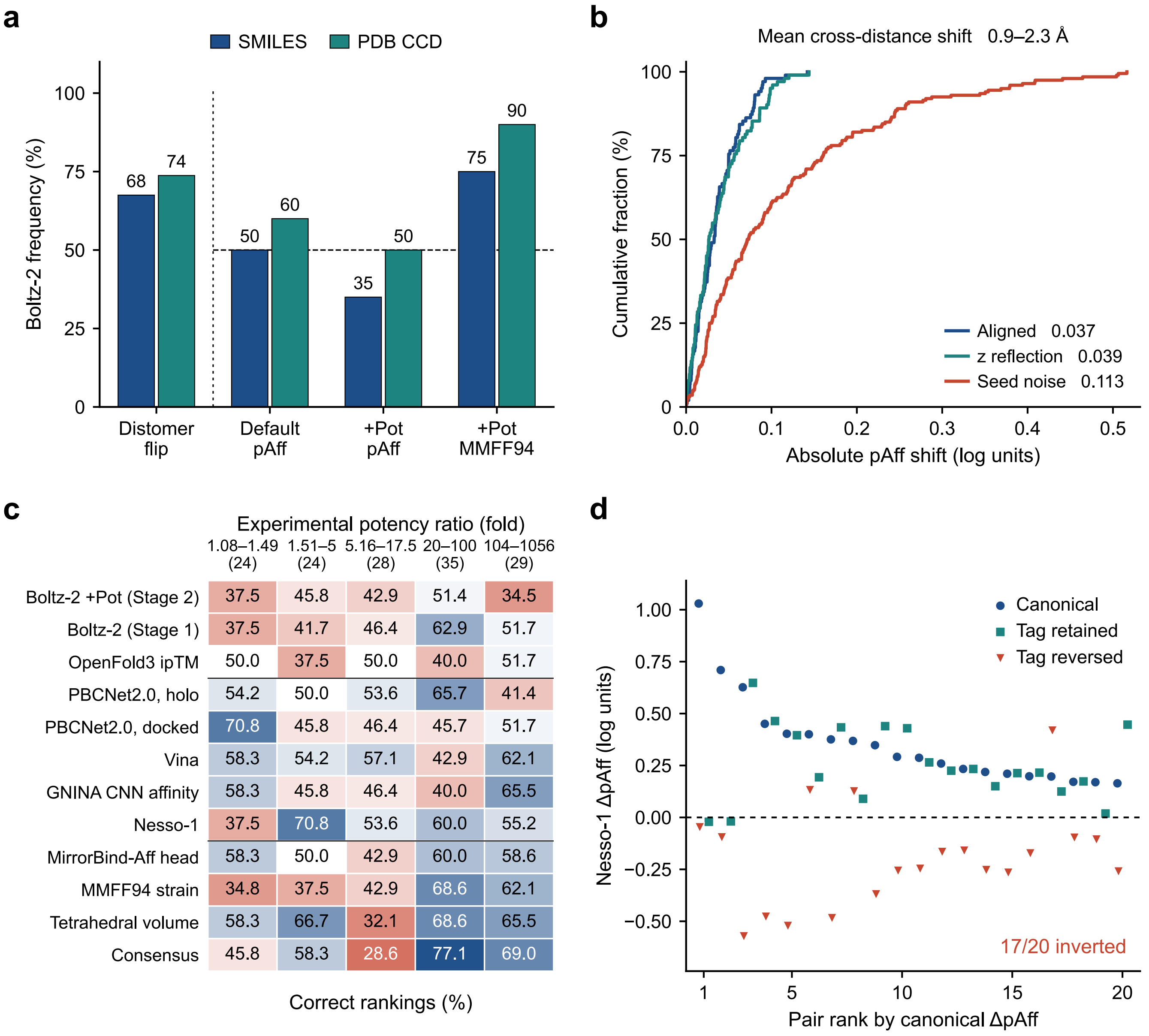



**c**

| | Experimental potency ratio (fold) | | | | |
| --- | --- | --- | --- | --- | --- |
| | 1.08–1.49 (24) | 1.51–5 (24) | 5.16–17.5 (28) | 20–100 (35) | 104–1056 (29) |
| Boltz-2 +Pot (Stage 2) | 37.5 | 45.8 | 42.9 | 51.4 | 34.5 |
| Boltz-2 (Stage 1) | 37.5 | 41.7 | 46.4 | 62.9 | 51.7 |
| OpenFold3 ipTM | 50.0 | 37.5 | 50.0 | 40.0 | 51.7 |
| PBCNet2.0, holo | 54.2 | 50.0 | 53.6 | 65.7 | 41.4 |
| PBCNet2.0, docked | 70.8 | 45.8 | 46.4 | 45.7 | 51.7 |
| Vina | 58.3 | 54.2 | 57.1 | 42.9 | 62.1 |
| GNINA CNN affinity | 58.3 | 45.8 | 46.4 | 40.0 | 65.5 |
| Nesso-1 | 37.5 | 70.8 | 53.6 | 60.0 | 55.2 |
| MirrorBind-Aff head | 58.3 | 50.0 | 42.9 | 60.0 | 58.6 |
| MMFF94 strain | 34.8 | 37.5 | 42.9 | 68.6 | 62.1 |
| Tetrahedral volume | 58.3 | 66.7 | 32.1 | 68.6 | 65.5 |
| Consensus | 45.8 | 58.3 | 28.6 | 77.1 | 69.0 |

Correct rankings (%)

**a**, Boltz-2 distomer flips and ranking accuracy for 20 stereoisomer pairs encoded as SMILES or PDB Chemical Component Dictionary (CCD) entries. Flip rates pool four trajectories per distomer. The other bars show the fraction of pairs ranked correctly by affinity (pAff) or strain. +Pot denotes default potentials. **b**, Cumulative distributions of absolute affinity shifts after reflecting only the ligand in 102 fixed complexes. The legend gives mean shifts. Seed noise uses all 200 pairwise contrasts across five seeds for 20 eutomers. **c**, Temporal-140 ranking accuracy by experimental potency ratio. Parentheses give pair counts. MMFF94 was available for 23 pairs in the first bin. Red and blue indicate accuracy below and above 50%, respectively. Stage 1 and the MirrorBind-Aff head use five-seed means. Consensus combines OpenFold3 drift with Boltz-2 strain and tetrahedral volume. **d**, Reordering SMILES to reverse the local chiral tag inverted 17 of 20 correct Nesso-1 patent rankings without changing molecular stereochemistry. Positive ΔpAff favors the eutomer.

#### Extended Data Fig. 2

### Input stereochemistry and the geometry of D-peptides and mirror folds

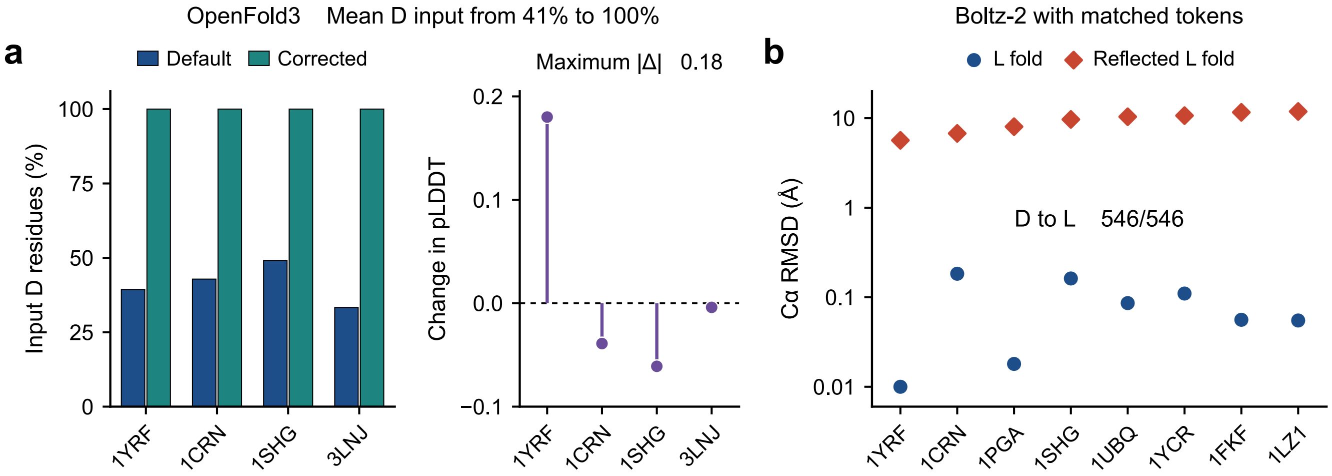



**c**

| | D-to-L flips (%) | | | | | | Positive $\varphi$ (%) | | | | | | Ramachandran vise (%) | | | | | |
|---|---|---|---|---|---|---|---|---|---|---|---|---|---|---|---|---|---|---|
| | B2 | +Pot | OF3 | PX | TFG | RF3 | B2 | +Pot | OF3 | PX | TFG | RF3 | B2 | +Pot | OF3 | PX | TFG | RF3 |
| 1CZQ | 0 | 0 | 0 | 0 | 0 | 7 | 100 | 100 | 100 | 93 | 100 | 100 | 0 | 0 | 0 | 7 | 0 | 0 |
| 2Q3I | 0 | 0 | 0 | 0 | 0 | 8 | 100 | 100 | 100 | 92 | 92 | 92 | 0 | 0 | 0 | 8 | 8 | 8 |
| 3MGN | 7 | 0 | 7 | 7 | 0 | 0 | 100 | 100 | 92 | 100 | 100 | 100 | 0 | 0 | 0 | 0 | 0 | 0 |
| 6PSA | 7 | 0 | 0 | 0 | 0 | 0 | 100 | 100 | 100 | 100 | 100 | 100 | 0 | 0 | 0 | 0 | 0 | 0 |
| 7YH8 | 74 | 0 | 0 | 0 | 0 | 89 | 0 | 100 | 100 | 100 | 100 | 0 | 29 | 0 | 0 | 0 | 0 | 6 |
| 3IWY | 58 | 0 | 0 | 8 | 0 | 0 | 0 | 10 | 100 | 90 | 100 | 100 | 50 | 90 | 0 | 0 | 0 | 0 |
| 6Y0X | 25 | 0 | 0 | 0 | 0 | 0 | 50 | 50 | 100 | 100 | 100 | 100 | 40 | 50 | 0 | 0 | 0 | 0 |
| 8F0Z | 47 | 0 | 0 | 0 | 0 | 100 | 0 | 7 | 100 | 87 | 93 | 0 | 60 | 93 | 0 | 13 | 7 | 0 |
| 8F10 | 29 | 0 | 12 | 0 | 0 | 53 | 27 | 0 | 87 | 100 | 93 | 40 | 47 | 100 | 0 | 0 | 7 | 7 |
| 4GLN | 15 | 0 | 4 | 4 | 0 | 0 | 71 | 63 | 92 | 92 | 96 | 98 | 17 | 37 | 4 | 4 | 4 | 2 |
| 7LL8 | 12 | 0 | 2 | 0 | 0 | 2 | 49 | 24 | 100 | 100 | 100 | 100 | 43 | 76 | 0 | 0 | 0 | 0 |
| 5NF0 | 33 | 0 | 50 | 17 | 0 | 0 | 100 | 100 | 75 | 75 | 100 | 25 | 0 | 0 | 0 | 0 | 0 | 75 |
| 6Q6X | 17 | 0 | 0 | 0 | 0 | 0 | 80 | 100 | 100 | 100 | 100 | 100 | 10 | 0 | 0 | 0 | 0 | 0 |
| 6Q79 | 33 | 0 | 17 | 0 | 0 | 0 | 75 | 75 | 100 | 100 | 100 | 100 | 0 | 25 | 0 | 0 | 0 | 0 |
| 6Q8H | 0 | 0 | 0 | 0 | 0 | 0 | 82 | 100 | 100 | 100 | 100 | 100 | 18 | 0 | 0 | 0 | 0 | 0 |
| 8F14 | 27 | 0 | 7 | 7 | 0 | 0 | 69 | 92 | 100 | 100 | 100 | 100 | 15 | 8 | 0 | 0 | 0 | 0 |
| 8F15 | 13 | 0 | 7 | 13 | 0 | 0 | 100 | 85 | 100 | 85 | 69 | 92 | 0 | 15 | 0 | 8 | 31 | 8 |
| 8F16 | 13 | 0 | 0 | 13 | 0 | 0 | 69 | 69 | 100 | 100 | 92 | 92 | 23 | 31 | 0 | 0 | 8 | 8 |
| 8F17 | 13 | 0 | 0 | 13 | 0 | 0 | 85 | 92 | 100 | 100 | 92 | 100 | 15 | 8 | 0 | 0 | 8 | 0 |
| 5N8W | 22 | 0 | 44 | 0 | 0 | 22 | 56 | 67 | 22 | 100 | 100 | 67 | 22 | 33 | 33 | 0 | 0 | 11 |
| 1ZEA | 25 | 0 | 12 | 25 | 0 | 25 | 83 | 83 | 83 | 83 | 83 | 67 | 0 | 17 | 17 | 0 | 17 | 17 |
| **Pooled** | **20.7** | **0.0** | **4.8** | **4.0** | **0.0** | **14.2** | **62.5** | **64.4** | **94.9** | **95.9** | **96.2** | **83.2** | **22.9** | **35.6** | **1.9** | **2.2** | **3.8** | **3.5** |

**a**, Correcting the OpenFold3 0.5.1 sequence builder with the change in PR #488 restored D-handed input coordinates in 4 systems. Changes in pLDDT are corrected minus default. Output D-to-L flips remained at 4/142. **b**, With residue tokens held fixed, Boltz-2 reverted all 546 chiral sites in reflected apo structures to L. Each prediction is compared with the corresponding L prediction and its exact reflection. **c**, Residue-level outcomes for 21 D-peptide complexes. B2 and +Pot denote Boltz-2 without and with default potentials. OF3 denotes OpenFold3 and RF3 denotes RoseTTAFold 3. PX and TFG indicate Protenix-v1 without and with training-free guidance. Flips are pooled over 353 D residues. Positive $\varphi$ and the vise (D stereochemistry with negative $\varphi$) are pooled over 315 interior D residues. For 7LL8, +Pot trapped 37/49 residues here and 35/49 in the independent sample shown in Fig. 1a.

#### Extended Data Fig. 3

### Timing of chiral steering and first-shell side-chain locking

**a**

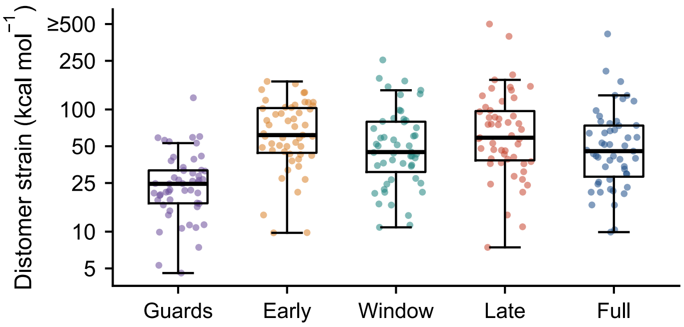


| Arm | Pair PB | Pair QC5 | Strain | RMS (°) | Max. (°) | Phys. fails |
| --- | --- | --- | --- | --- | --- | --- |
| Guards | 3 | 3 | 24.6 | 2.41 | 6.89 | 0 |
| Early | 42 | 33 | 61.7 | 4.76 | 14.78 | 0 |
| **Window** | **46** | **39** | **44.8** | **3.78** | **11.99** | **0** |
| Late | 48 | 38 | 58.7 | 4.52 | 13.68 | 3 |
| Full | 47 | 42 | 45.6 | 3.55 | 11.49 | 0 |

**b**

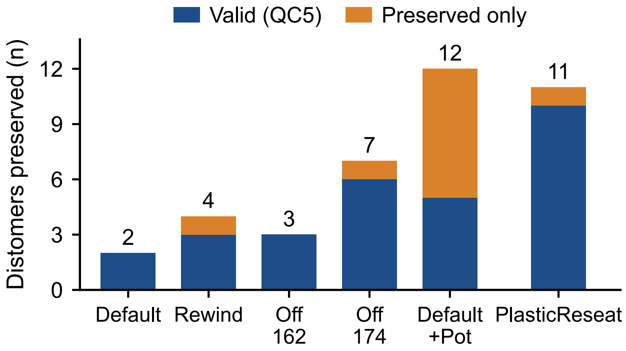


**c**

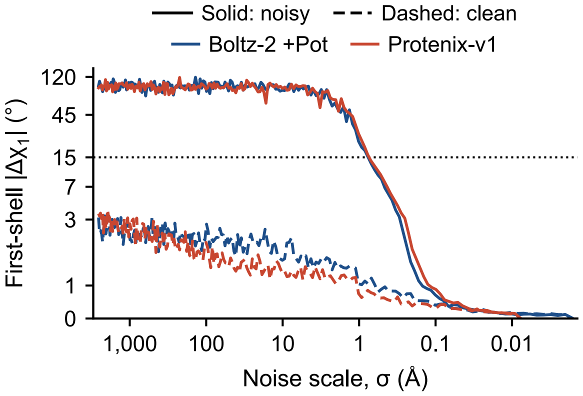


**d**

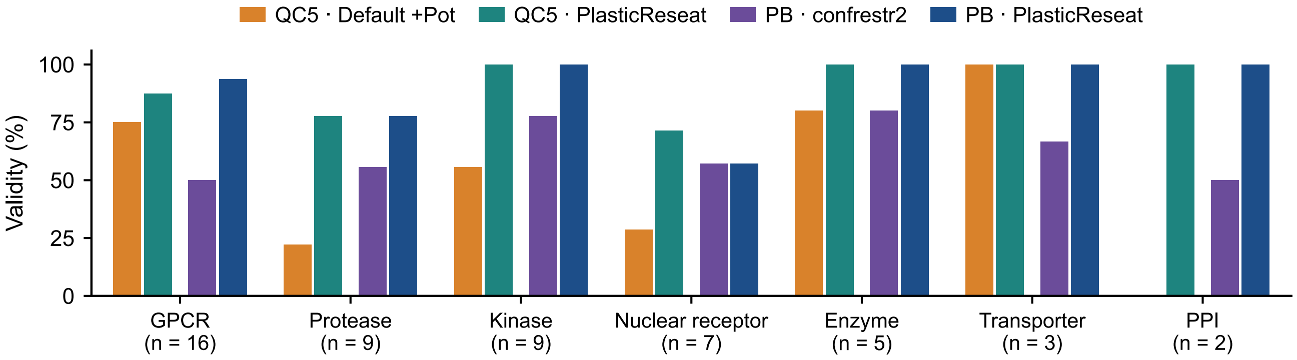


**a**, Distomer MMFF94 strain across Core-51. Points denote individual cliffs, boxes the interquartile range, bars the median and whiskers the most extreme observations within 1.5 interquartile ranges. Early, window and late steering span steps 105–139, 140–174 and 165–199, respectively. The table gives pair counts passing PoseBusters (PB) or five-criterion validation (QC5), median strain (kcal $mol^{-1}$), median root-mean-square and maximum bond-angle deviations and physical PB failures among 102 complexes. **b**, Distomer preservation after rewind or chiral shutoff after the indicated step in 12 cliffs. Amber indicates preservation with failed QC5. **c**, Median first-shell deviations from the final $\chi 1$ angle across 24 distomers in noisy iterates (solid) and clean estimates (dashed). The nonlinear y axis is linear through 3° and logarithmic above 3°. The dotted line marks 15°. **d**, Distomer QC5 and joint pair PB by target family in independent evaluations. PPI, protein–protein interaction.

##### Extended Data Fig. 4

### Complete ten-target six-arm virtual pocket mutagenesis atlas

**a** **Distomer MMFF94 strain with Default +Pot (kcal $mol^{-1}$)**

| | ESR1 | BACE1 | REN | AR | ROCK1 | MDM2 | BTK | ADORA1 | MAOB | SLC6A4 |
|---|---|---|---|---|---|---|---|---|---|---|
| Wild type | **≥500** | **≥500** | **465.7** | **180.5** | **160.2** | **141.1** | **128.0** | **94.9** | **46.9** | **46.1** |
| Distal Ala | **≥500**<br>K531A | **≥500**<br>T293A | **438.4**<br>Y228A | **186.4**<br>R753A | **157.0**<br>K105A | **144.8**<br>F86A | **133.2**<br>I472A | **108.0**<br>N184A | **34.1**<br>Y326A | **50.7**<br>L443A |
| Near control | **≥500**<br>L384A | **≥500**<br>S96A | **≥500**<br>T151A | **124.1**<br>M743A | **27.5**<br>V90A | **137.7**<br>L54A | **125.4**<br>L408A | **40.3**<br>F171A | **13.9**<br>Y398A | **47.7**<br>Y176A |
| Wall trim | **≥500**<br>F404L | **≥500**<br>D93N | **22.1**<br>F190L | **171.9**<br>N706S | **163.3**<br>D160N | **145.4**<br>V93A | **103.7**<br>V416A | **106.8**<br>I274V | **44.7**<br>Q206N | **48.2**<br>Y95F |
| Wall Ala | **≥500**<br>F404A | **33.9**<br>D93A | **19.6**<br>F190A | **184.3**<br>N706A | **185.7**<br>D160A | **145.8**<br>V93A | **104.5**<br>V416A | **91.7**<br>I274A | **16.4**<br>Q206A | **43.1**<br>Y95A |
| Double Ala | **33.2**<br>+ L346A | **33.7**<br>+ I179A | **19.8**<br>+ Q85A | **175.2**<br>+ T878A | **164.2**<br>+ D202A | **143.7**<br>+ H96A | **104.0**<br>+ L528A | **80.7**<br>+ I69A | **8.7**<br>+ F343A | **60.4**<br>+ D98A |

**b** **Distomer inversions across eight Default samples**

| | ESR1 | BACE1 | REN | AR | ROCK1 | MDM2 | BTK | ADORA1 | MAOB | SLC6A4 |
|---|---|---|---|---|---|---|---|---|---|---|
| Wild type | **8** | **8** | **8** | **8** | **8** | **8** | **8** | **8** | **8** | **6** |
| Distal Ala | **8** | **8** | **8** | **8** | **7** | **8** | **8** | **8** | **8** | **3** |
| Near control | **8** | **8** | **8** | **8** | **7** | **8** | **8** | **7** | **1** | **4** |
| Wall trim | **8** | **8** | **0** | **8** | **7** | **8** | **8** | **8** | **8** | **6** |
| Wall Ala | **8** | **0** | **0** | **8** | **8** | **8** | **8** | **8** | **6** | **2** |
| Double Ala | **8** | **0** | **0** | **8** | **8** | **8** | **8** | **8** | **5** | **7** |

**a**, Median distomer MMFF94 strain across three Boltz-2 predictions with default potentials (+Pot) for each target and substitution. Targets are ordered by wild-type strain. Red shading scales with the square root of strain, capped at 500 kcal $mol^{-1}$. Distal and nearby alanine substitutions serve as controls. Wall trim substitutes a residue of similar chemistry at the first wall position, whereas Wall Ala replaces it with alanine. The two substitutions coincide for MDM2 and BTK. In the double mutant, + marks the second substitution added to Wall Ala. **b**, Number of distomer inversions among eight unsteered predictions for the same substitutions. All six arms used the wild-type sequence alignment for each target.

#### Extended Data Fig. 5

### Local stereochemistry and global folding across LoRA depths

**a**

| | L RMSD (Å) | | | | | D RMSD (Å) | | | | | L $\varphi > 0$ (%) | | | | | D $\varphi > 0$ (%) | | | | | D → L (%) | | | | |
|---|---|---|---|---|---|---|---|---|---|---|---|---|---|---|---|---|---|---|---|---|---|---|---|---|---|
| | Def. | 0 | 16 | 32 | 48 | Def. | 0 | 16 | 32 | 48 | Def. | 0 | 16 | 32 | 48 | Def. | 0 | 16 | 32 | 48 | Def. | 0 | 16 | 32 | 48 |
| 1YRF | 0.50 | 0.55 | 0.56 | 0.63 | 0.59 | 11.9 | 6.0 | 5.5 | 6.4 | 6.3 | 0 | 0 | 0 | 0 | 0 | 3 | 16 | 6 | 45 | 61 | 67 | 52 | 6 | 0 | 0 |
| 1CRN | 0.46 | 0.46 | 0.46 | 0.59 | 0.47 | 9.2 | 9.3 | 9.0 | 9.7 | 8.3 | 0 | 0 | 0 | 0 | 0 | 30 | 28 | 30 | 82 | 50 | 26 | 36 | 12 | 0 | 5 |
| 1PGA | 0.29 | 0.28 | 0.27 | 0.28 | 0.28 | 11.4 | 11.4 | 11.2 | 11.5 | 11.2 | 2 | 2 | 2 | 2 | 2 | 46 | 44 | 34 | 46 | 64 | 31 | 37 | 10 | 2 | 0 |
| 1SHG | 0.46 | 0.42 | 0.42 | 0.43 | 0.45 | 9.6 | 9.7 | 9.6 | 9.8 | 9.8 | 4 | 4 | 4 | 4 | 4 | 40 | 51 | 75 | 75 | 70 | 42 | 36 | 2 | 0 | 0 |
| 1UBQ | 1.12 | 1.12 | 1.12 | 1.13 | 1.08 | 10.3 | 11.1 | 12.0 | 11.4 | 11.5 | 4 | 4 | 4 | 4 | 4 | 30 | 84 | 97 | 99 | 99 | 57 | 21 | 0 | 0 | 0 |
| 1YCR | 0.90 | 0.86 | 0.87 | 0.94 | 0.87 | 12.2 | 12.5 | 12.3 | 12.9 | 13.4 | 1 | 1 | 1 | 1 | 1 | 15 | 22 | 52 | 62 | 68 | 44 | 51 | 4 | 0 | 0 |
| 1FKF | 0.44 | 0.44 | 0.46 | 0.46 | 0.45 | 11.8 | 11.7 | 11.8 | 11.7 | 11.7 | 3 | 3 | 3 | 3 | 3 | 19 | 16 | 40 | 53 | 56 | 81 | 82 | 32 | 7 | 9 |
| 1LZ1 | 0.42 | 0.43 | 0.44 | 0.41 | 0.41 | 13.3 | 13.7 | 13.2 | 13.1 | 13.2 | 6 | 6 | 6 | 6 | 6 | 20 | 23 | 29 | 46 | 28 | 58 | 55 | 22 | 6 | 10 |

**b**

| | D → L (%) | | | | | Positive $\varphi$ (%) | | | | | Ramachandran vise (%) | | | | |
|---|---|---|---|---|---|---|---|---|---|---|---|---|---|---|---|
| | Def. | 0 | 16 | 32 | 48 | Def. | 0 | 16 | 32 | 48 | Def. | 0 | 16 | 32 | 48 |
| 1CZQ | 0 | 0 | 0 | 0 | 0 | 93 | 100 | 100 | 100 | 100 | 7 | 0 | 0 | 0 | 0 |
| 2Q3I | 0 | 0 | 0 | 0 | 0 | 100 | 100 | 100 | 100 | 100 | 0 | 0 | 0 | 0 | 0 |
| 3MGN | 7 | 7 | 0 | 0 | 0 | 100 | 100 | 100 | 100 | 100 | 0 | 0 | 0 | 0 | 0 |
| 6PSA | 7 | 7 | 0 | 0 | 0 | 100 | 100 | 100 | 100 | 100 | 0 | 0 | 0 | 0 | 0 |
| 7YH8 | 5 | 5 | 0 | 0 | 0 | 100 | 100 | 100 | 0 | 100 | 0 | 0 | 0 | 100 | 0 |
| **3IWY** | 67 | 67 | 8 | 0 | 0 | 0 | 0 | 0 | 0 | 0 | 40 | 30 | 100 | 100 | 100 |
| 6Y0X | 25 | 42 | 0 | 0 | 0 | 70 | 60 | 80 | 90 | 80 | 10 | 10 | 20 | 10 | 20 |
| **8F0Z** | 41 | 59 | 6 | 0 | 0 | 7 | 0 | 0 | 0 | 0 | 53 | 40 | 93 | 100 | 100 |
| **8F10** | 35 | 35 | 6 | 0 | 0 | 13 | 13 | 0 | 0 | 0 | 53 | 47 | 93 | 100 | 93 |
| 4GLN | 6 | 11 | 0 | 0 | 0 | 81 | 92 | 92 | 90 | 85 | 15 | 6 | 8 | 10 | 15 |
| **7LL8** | 16 | 6 | 0 | 0 | 0 | 45 | 92 | 79 | 98 | 96 | 41 | 6 | 21 | 2 | 4 |
| 5NF0 | 33 | 33 | 0 | 0 | 0 | 100 | 100 | 100 | 100 | 100 | 0 | 0 | 0 | 0 | 0 |
| 6Q6X | 8 | 0 | 0 | 0 | 0 | 70 | 80 | 100 | 100 | 100 | 30 | 20 | 0 | 0 | 0 |
| 6Q79 | 33 | 33 | 0 | 0 | 0 | 25 | 50 | 100 | 100 | 100 | 50 | 25 | 0 | 0 | 0 |
| 6Q8H | 8 | 8 | 0 | 0 | 0 | 82 | 91 | 91 | 91 | 100 | 9 | 9 | 9 | 9 | 0 |
| 8F14 | 20 | 13 | 0 | 0 | 0 | 77 | 92 | 100 | 92 | 92 | 15 | 0 | 0 | 8 | 8 |
| 8F15 | 13 | 33 | 0 | 0 | 0 | 92 | 85 | 100 | 100 | 92 | 8 | 8 | 0 | 0 | 8 |
| 8F16 | 13 | 20 | 0 | 0 | 0 | 85 | 85 | 92 | 92 | 92 | 8 | 8 | 8 | 8 | 8 |
| 8F17 | 7 | 20 | 0 | 0 | 0 | 92 | 92 | 100 | 100 | 100 | 0 | 0 | 0 | 0 | 0 |
| 5N8W | 33 | 56 | 0 | 0 | 0 | 56 | 56 | 89 | 100 | 89 | 11 | 0 | 11 | 0 | 11 |
| 1ZEA | 38 | 38 | 0 | 0 | 0 | 83 | 83 | 100 | 83 | 83 | 0 | 0 | 0 | 17 | 17 |

**c**

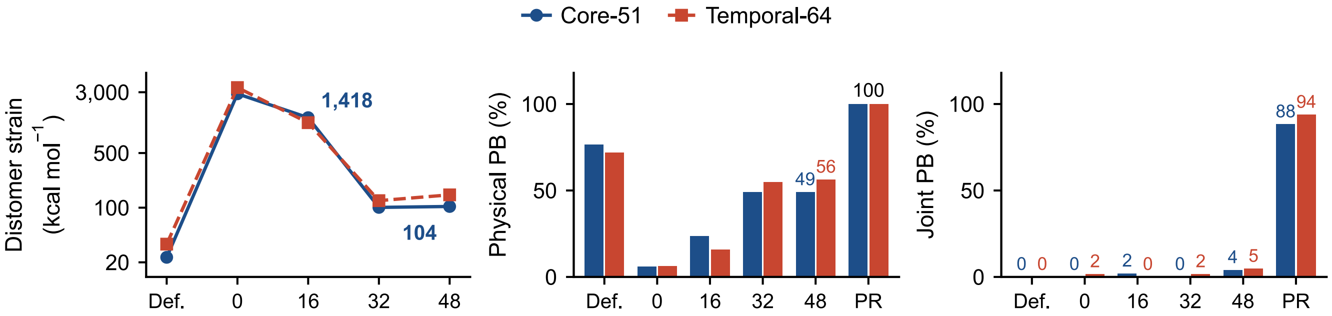


**a**, Apo-8 $C\alpha$ RMSD relative to native L and reflected D structures, positive $\varphi$ and D-to-L inversions. The median L-to-D inversion rate was zero for every fold and model. Def. denotes Default. Numbers above columns give adapted Pairformer layers. Zero denotes diffusion-only adaptation and 48 includes the MSA module and input embedder. **b**, Medians of three samples per D-peptide. Darker shading denotes higher values within each metric. Bold identifiers mark MDM2 complexes and D-VEGF (7LL8). The latter reaches 98% and 96% positive $\varphi$ with 2% and 4% vise at 32 and 48 layers, respectively. **c**, Median uncapped distomer MMFF94 strain, distomer physical PoseBusters (PB) validity and joint validity of both isomers. The two deeper models add covalent supervision. Physical and stereochemical checks must coincide within a conformer before majority voting. PR denotes the independent PlasticReseat evaluation, including sulfoxide correction for Temporal-64.

**Supplementary Table 1**

### Benchmark cohorts, leakage controls, runtimes and open-source checkpoints

#### 1.1 Cohorts and experimental units

| Cohort | n | Unit | Composition and use |
| --- | ---: | --- | --- |
| Affinity training | 992 | Pairs | 301 targets across five potency bins |
| LoRA training | 1,935 | Complexes | After three geometry checks on 1,984 structures |
| Mirror replay | 419 | Monomers | From 36,822 candidate PDB structures |
| ChiralBench-150 | 150 | Cliff pairs | 115 targets with cliffs and 123 including 36 flat controls |
| Core-51 | 51 | Cliff pairs | 7 target families within ChiralBench-150 |
| Matched-51 | 51 | Flat pairs | 44 exact pocket matches, remainder family matched |
| Temporal-140 | 140 | Patent pairs | 23 targets held out from affinity training |
| Temporal-64 | 64 | Patent pairs | ≥20-fold, 32 enantiomer and 32 epimer pairs |
| Clinical biaryls | 9 | Drugs | Class-3 atropisomers with and without $sp^3$ centers |
| Pure axial | 36 | Complexes | PDB biaryls, opposite-sign conformers |
| Sulfoxides | 16 | Molecules | 7 pairs plus standalone clinical controls |
| D-peptides | 21 | Complexes | 353 model and 340 resolved D-residues |
| Apo-8 | 8 | Folds | 546 non-glycine residues |
| Holo-20 | 20 | Pairs | 80 complexes in receptor–ligand mirror squares |
| Dual crystals | 20 | PDB pairs | 18 human targets, 11 conserved scaffolds |
| *De novo* design | 80 | Designs | 30 target-preserving designs selected for refolding |
| StereoCube-24 | 24 | Series | 128 isomers across 12 clinical and 12 patent series |
| Clinical drugs | 16 | Drugs | 10 marketed as single enantiomers in the US |
| FEP+ | 199 | Ligands | 8 targets, 57 ligands with assigned stereocenters |

#### 1.2 Separation of training and evaluation sets

| Comparison | Measure | Result |
| --- | --- | ---: |
| Training vs held-out sets | Target, sequence, scaffold and ligand violations | 0 |
| Training vs legacy sets / Temporal-140 | Maximum ECFP4 Tanimoto similarity | 0.6269 / 0.3596 |
| Training vs Temporal-140 | Maximum sequence 5-mer Jaccard index | 0.1262 |
| Temporal-140 vs PDB CCD | Exact 2D hits among 45,227 dictionary entries | 0 |
| StereoCube-24 vs training | Shared ligand keys / UniProt identifiers | 0 / 0 |
| StereoCube vs ChiralBench | Overlapping ligand connectivity keys | 0 |
| Mirror replay vs test | Maximum sequence identity | 29.89% |
| Mirror replay vs test | Shared 6-mers / PDB, UniProt, CATH or SCOP | 0 / 0 |

#### 1.3 Core-51 runtimes on one RTX 3090 and open-source checkpoints

| Boltz-2 sampler | Complexes | Median (s) | IQR (s) | Mean (s) | Diffusion (s) |
| --- | ---: | ---: | ---: | ---: | ---: |
| Default, K = 1 | 102 | 21.4 | 14.2–31.4 | 25.1 | 8.3 |
| Default, K = 3 | 102 | 35.4 | 22.0–52.6 | 40.2 | 21.7 |
| Default +Pot | 102 | 51.1 | 38.4–68.1 | 56.2 | 38.1 |
| confrestr2 | 102 | 84.5 | 79.6–96.0 | 90.0 | — |
| PlasticReseat | 102 | 50.5 | 37.8–67.8 | 55.9 | 37.7 |

| Model or tool | Version | Checkpoint or role | SHA-256 prefix |
| --- | --- | --- | ---: |
| Boltz-2 | 2.2.1 | boltz2_conf.ckpt | 090e82ac8c92 |
| Boltz-2 | 2.2.1 | boltz2_aff.ckpt | dcc5cd3722b1 |
| OpenFold3 | 0.5.1 | of3-ob-2025-06-30-174k.pt | bd43301c011d |
| RF3 | 1.0.0 | rf3_foundry_01_24_latest_remapped.ckpt | 364ef592fd80 |
| Protenix-v1 | 2.0.0 | protenix_base_default_v1.0.0.pt | — |
| Chai-1 | 0.6.1 | Chai-1 with ESM2 | — |
| BoltzGen-1 | 0.3.2 | boltzgen1_diverse.ckpt | — |

Times are per complex, including diffusion. IQR gives the 25th and 75th percentiles. Diffusion times are medians. Dashes mark unreported values. RF3 uses rc-foundry. Sheet S1 gives the full recorded digests.

Supplementary Data 1 · **MirrorBind_Supplementary_Data.xlsx**
Full per-complex, per-cube and per-target records, 128 StereoCube isomers, 24-method leaderboard, 36 pure-axial PDB entries, 21 D-peptides, 30 *de novo* designs, frustration normalization and FEP+.

#### Supplementary Table 2

### Master table of exact statistical tests across all benchmarks and scales

#### 2.1 Core-51, prospective patents, sampling and PoseBusters

| Core-51 model | EUT flips | DIS flips | DIS 95% CI (%) | Both QC5 | QC5 95% CI (%) | Flip *P* | QC5 *P* |
| --- | --- | --- | --- | --- | --- | --- | --- |
| Boltz-2 | 8 | 42 | 69.7–90.4 | 1 | 0.3–10.3 | $1.16 \times 10^{-6}$ | $4.55 \times 10^{-13}$ |
| BoltzGen-1 | 9 | 39 | 63.2–86.0 | 3 | 2.0–15.9 | $1.52 \times 10^{-5}$ | $1.82 \times 10^{-12}$ |
| OpenFold3 | 14 | 36 | 57.0–81.3 | 1 | 0.3–10.3 | 0.00209 | $4.55 \times 10^{-13}$ |
| Protenix-v1 | 8 | 34 | 53.0–78.0 | 3 | 2.0–15.9 | $4.23 \times 10^{-5}$ | $1.82 \times 10^{-12}$ |
| Chai-1 | 15 | 34 | 53.0–78.0 | 3 | 2.0–15.9 | 0.00794 | $1.82 \times 10^{-12}$ |
| RF3 | 7 | 23 | 32.3–58.6 | 13 | 15.5–38.9 | 0.00372 | $6.94 \times 10^{-8}$ |
| PlasticReseat | 1 | 5 | 4.3–21.0 | 43 | 72.0–91.8 | 0.219 | — |

Counts are out of 51 pairs. McNemar tests compare eutomer (EUT) and distomer (DIS) flips, and joint five-check validity (QC5) against PlasticReseat (PR). RF3 uses the top of three samples. ChiralDrift excludes ties.

| ChiralDrift and input controls | n | Counts | Estimate | 95% CI | Unit | Test | *P* |
| --- | --- | --- | --- | --- | --- | --- | --- |
| Core-51, native ensemble | 51 | 43/51 | 84.3 | 72.0–91.8 | % | B | $6.87 \times 10^{-7}$ |
| Core-51, first sample | 51 | 42/51 | 82.4 | 69.7–90.4 | % | B | $3.39 \times 10^{-6}$ |
| Temporal-64, binary | 51 | 36/51 | 70.6 | 57.0–81.3 | % | B | 0.00460 |
| Temporal-64, per center | 53 | 40/53 | 75.5 | 62.4–85.1 | % | B | $2.69 \times 10^{-4}$ |
| Temporal-64, 2026 centers | 10 | 9/10 | 90.0 | 59.6–98.2 | % | B | 0.0215 |
| By unseen target | 17 | 13/17 | 76.5 | 52.7–90.4 | % | B | 0.0490 |
| Epimers, cliff vs spectator centers | 100 | 32/120 → 61/100 | 61.0 | 51.2–70.0 | % | F | $3.29 \times 10^{-7}$ |
| Nesso-1, ChiralBench-150 inversions | 20 | 0 → 20/20 | 100.0 | 83.9–100.0 | % | M | $1.91 \times 10^{-6}$ |
| Nesso-1, Temporal-140 inversions | 20 | 0 → 17/20 | 85.0 | 64.0–94.8 | % | M | $1.53 \times 10^{-5}$ |

| Diffusion and first-shell geometry | n | Counts | Estimate | 95% CI | Unit | Test | *P* |
| --- | --- | --- | --- | --- | --- | --- | --- |
| DIS flips, cliffs vs flat controls | 51 | 11/24 → 41/51 | 80.4 | 67.5–89.0 | % | F | 0.00625 |
| Core-51, late activation (DIS − EUT) | 51 | — | 37.8 | 25.2–49.3 | pp | W | $3.96 \times 10^{-7}$ |
| Flat-24, late activation (DIS − EUT) | 24 | — | 9.2 | −8.8 to 26.1 | pp | W | 0.360 |
| Clean lock before inversion | 36 | 34/36 | 94.4 | 81.9–98.5 | % | B | $1.94 \times 10^{-8}$ |
| Noisy lock before late collapse | 24 | 20/24 | 83.3 | 64.1–93.3 | % | B | 0.00154 |
| DIS strain, Distal − wild type | 10 | — | −1.1 | −8.3 to 5.0 | kcal $mol^{-1}$ | W | 0.742 |
| DIS strain, Double Ala − distal | 10 | — | −142.9 | −278.2 to −17.6 | kcal $mol^{-1}$ | W | 0.0195 |

| Core-51 window | Steps | PB | QC5 | Strain | PB *P* | QC5 *P* | Strain *P* | n[1] | Matched *P* |
| --- | --- | --- | --- | --- | --- | --- | --- | --- | --- |
| Guards only | — | 3 | 3 | 24.6 | $2.27 \times 10^{-13}$ | $2.91 \times 10^{-11}$ | $3.27 \times 10^{-10}$ | — | — |
| Pre-anchor | 105–139 | 42 | 33 | 61.7 | 0.125 | 0.0312 | $6.42 \times 10^{-5}$ | 43 | $1.03 \times 10^{-8}$ |
| Bifurcation | 140–174 | 46 | 39 | 44.8 | — | — | — | — | — |
| Late | 165–199 | 48 | 38 | 58.7 | 0.500 | 1.00 | $2.60 \times 10^{-5}$ | 47 | $3.38 \times 10^{-6}$ |
| Full reference | 0–174 | 47 | 42 | 45.6 | 1.00 | 0.250 | 0.707 | — | — |

PB and QC5 count valid pairs (McNemar). Strain is median DIS MMFF94 in kcal $mol^{-1}$ (signed ranks). The reference for all tests is the bifurcation window. [1]Matched comparisons require DIS retention in both arms.

| PlasticReseat and ranking | n | Counts | Estimate | 95% CI | Unit | Test | *P* |
| --- | --- | --- | --- | --- | --- | --- | --- |
| Core-51 PB vs Default | 51 | 0 → 45/51 | 88.2 | 76.6–94.5 | % | M | $5.68 \times 10^{-14}$ |
| Core-51 PB vs +Pot | 51 | 48 → 45/51 | 88.2 | 76.6–94.5 | % | M | 0.250 |
| Core-51 PB vs confrestr2 | 51 | 31 → 45/51 | 88.2 | 76.6–94.5 | % | M | 0.00434 |
| Core-51 all angles vs confrestr2 | 51 | 24 → 36/51 | 70.6 | 57.0–81.3 | % | M | 0.0428 |
| Core-51 center angles vs confrestr2 | 51 | 20 → 38/51 | 74.5 | 61.1–84.5 | % | M | 0.00294 |
| Temporal-64 PB vs Default | 64 | 2 → 60/64 | 93.8 | 85.0–97.5 | % | M | $6.94 \times 10^{-18}$ |
| Temporal-64 PB vs +Pot | 64 | 53 → 60/64 | 93.8 | 85.0–97.5 | % | M | 0.0654 |
| Temporal-64 pooled PB vs +Pot | 128 | 112 → 124/128 | 96.9 | 92.2–98.8 | % | M | 0.00418 |
| Protenix-v1 PB vs default | 51 | 0 → 49/51 | 96.1 | 86.8–98.9 | % | M | $3.55 \times 10^{-15}$ |
| Protenix-v1 PB vs TFG | 51 | 49 → 49/51 | 96.1 | 86.8–98.9 | % | M | 1.00 |
| Protenix-v1 angles vs TFG | 51 | 32 → 42/51 | 82.4 | 69.7–90.4 | % | M | 0.00635 |
| Temporal-64, Stage 1 vs Stage 2 | 64 | 28 → 37/64 | 57.8 | 45.6–69.1 | % | M | 0.0117 |
| Core-51 DIS strain, PR − +Pot | 51 | — | −45.7 | −70.7 to −24.8 | kcal $mol^{-1}$ | W | $3.18 \times 10^{-9}$ |
| Temporal-64 QC5, PR-S vs RF3 | 64 | 10 → 55/64 | 85.9 | 75.4–92.4 | % | M | $5.68 \times 10^{-14}$ |

Fig. 4a QC5 95% CIs (%) for Core-51 DIS (default, +Pot, PR) are 8.2–28.0, 41.4–67.7, 76.6–94.5. Temporal-64 pairs (+Pot, PR, PR-S) give 35.2–58.9, 66.6–86.5, 75.4–92.4. Sulfoxides (+Pot, PR-S) give 0.0–21.5, 78.5–100.0. Training complexes and pairs give 96.7–98.1, 94.0–96.6. PR vs +Pot gives McNemar P of $1.53 \times 10^{-5}$ (Core-51 DIS) and $3.59 \times 10^{-5}$ (Temporal-64 pairs).

PB denotes joint PoseBusters validity unless pooled. Temporal-64 uses PR with sulfoxide correction (PR-S). See test codes on p. 10.

#### Supplementary Table 2 (continued)

### Master table of exact statistical tests across all benchmarks and scales

#### 2.2 Cross-scale tests, *de novo* design, adaptation depth and translation

| Axial and pyramidal chirality | n | Counts | Estimate | 95% CI | Unit | Test | *P* |
|---|---|---|---|---|---|---|---|
| Sulfoxide QC5, PR-S vs +Pot | 14 | 0 → 14/14 | 100.0 | 78.5–100.0 | % | M | $1.22 \times 10^{-4}$ |
| Clinical axis, PR-Axial vs +Pot | 9 | 0 → 8/9 | 88.9 | 56.5–98.0 | % | M | 0.00781 |
| Clinical axis, MMFF94 wins | 9 | 9/9 | 100.0 | 70.1–100.0 | % | W | 0.00391 |
| Pure-axial PDB, both retained vs +Pot | 36 | 3 → 30/36 | 83.3 | 68.1–92.1 | % | M | $1.49 \times 10^{-8}$ |
| Pure-axial PDB, MMFF94 wins | 36 | 32/36 | 88.9 | 74.7–95.6 | % | W | $3.11 \times 10^{-8}$ |

| D-peptides and mirror folds | n | Counts | Estimate | 95% CI | Unit | Test | *P* |
|---|---|---|---|---|---|---|---|
| D-peptide ipTM, D − L (Boltz-2) | 21 | — | −0.165 | −0.229 to −0.106 | ipTM | W | $1.81 \times 10^{-5}$ |
| D-peptide ipTM, D − L (OpenFold3) | 21 | — | 0.200 | 0.151–0.254 | ipTM | W | $1.91 \times 10^{-6}$ |
| D-peptide vise, D-Rama − +Pot | 21 | — | −23.4 | −37.7 to −10.9 | pp | W | $4.88 \times 10^{-4}$ |
| Apo-8, D − L (OpenFold3) | 8 | — | −25.0 | −30.3 to −20.5 | pLDDT | W | 0.00781 |
| Apo-8, D − L (Protenix-v1) | 8 | — | −38.2 | −47.6 to −31.4 | pLDDT | W | 0.00781 |
| Holo-20, parity − cliff (B2 +Pot) | 20 | — | 0.936 | 0.656–1.215 | log | W | $1.91 \times 10^{-6}$ |
| Holo-20, parity − cliff (RF3) | 20 | — | 0.541 | 0.474–0.589 | ipTM | W | $1.91 \times 10^{-6}$ |
| Apo-8 mirror RMSD, D − L (RF3) | 8 | — | 3.9 | 0.9–6.9 | Å | W | 0.00781 |

| BoltzGen-1 *de novo* designs | n | Counts | Estimate | 95% CI | Unit | Test | *P* |
|---|---|---|---|---|---|---|---|
| Generator flips | 80 | 39/80 | 48.8 | 38.1–59.5 | % | B | 0.911 |
| Collapse, majority of three | 30 | 27 → 2/30 | 6.7 | 1.8–21.3 | % | M | $5.96 \times 10^{-8}$ |
| Joint PB, first sample | 30 | 3 → 28/30 | 93.3 | 78.7–98.2 | % | M | $5.96 \times 10^{-8}$ |
| Pooled PB, first sample | 60 | 25 → 58/60 | 96.7 | 88.6–99.1 | % | M | $2.33 \times 10^{-10}$ |
| Pocket agreement, center angles | 30 | 25/30 | 83.3 | 66.4–92.7 | % | F | $6.38 \times 10^{-4}$ |

| FullTrunk-LoRA | n | Counts | Estimate | 95% CI | Unit | Test | *P* |
|---|---|---|---|---|---|---|---|
| Apo-8 D-to-L flips vs default | 8 | — | −47.8 | −59.2 to −36.6 | pp | W | 0.00781 |
| Apo-8 positive φ vs default | 8 | — | 36.6 | 22.9–50.6 | pp | W | 0.00781 |
| D-peptide flips vs default | 21 | — | −19.8 | −27.1 to −13.0 | pp | S | $3.81 \times 10^{-6}$ |
| Core-51 mean DIS strain vs Top16 | 51 | — | −1,790.3 | −2,286.6 to −1,343.3 | kcal $mol^{-1}$ | W | $8.88 \times 10^{-16}$ |
| Core-51 physical PB vs Top16 | 51 | 12 → 25/51 | 49.0 | 35.9–62.3 | % | M | 0.00235 |
| Temporal-64 physical PB vs Top16 | 64 | 10 → 36/64 | 56.2 | 44.1–67.7 | % | M | $2.98 \times 10^{-8}$ |

| StereoCube-24 | n | Counts | Estimate | 95% CI | Unit | Test | *P* |
|---|---|---|---|---|---|---|---|
| Bond-angle strain, top 1 | 24 | 15/24 | 62.5 | 42.7–78.8 | % | R | $8.43 \times 10^{-6}$ |
| Shared CNNaff, top 1 | 24 | 14/24 | 58.3 | 38.8–75.5 | % | R | $5.26 \times 10^{-5}$ |
| MirrorBind-Aff head, top 1 | 24 | 12/24 | 50.0 | 31.4–68.6 | % | R | 0.00125 |
| Angle top 1 vs +Pot pAff | 24 | 3 → 15/24 | 62.5 | 42.7–78.8 | % | M | $4.88 \times 10^{-4}$ |
| Whole-cube QC5 vs +Pot | 24 | 3 → 19/24 | 79.2 | 59.5–90.8 | % | M | $3.05 \times 10^{-5}$ |
| Isomer QC5 vs +Pot | 128 | 80 → 119/128 | 93.0 | 87.2–96.3 | % | M | $3.82 \times 10^{-11}$ |

| FEP+ and clinical translation | n | Counts | Estimate | 95% CI | Unit | Test | *P* |
|---|---|---|---|---|---|---|---|
| FEP+ chiral MAE, 4 targets | 21 | — | −0.112 | −0.191 to −0.038 | kcal $mol^{-1}$ | S | 0.00988 |
| FEP+ chiral MAE, 5 targets | 57 | — | −0.048 | −0.093 to −0.005 | kcal $mol^{-1}$ | MC | 0.0331 |
| Clinical-16, MirrorBind-Aff pK | 16 | 14/16 | 87.5 | 64.0–96.5 | % | B | 0.00418 |
| Clinical-16, MMFF94 | 16 | 15/16 | 93.8 | 71.7–98.9 | % | B | $5.19 \times 10^{-4}$ |
| ChiralBench-150, vs Boltz-2 +Pot | 150 | 75 → 116/150 | +27.33 | 16.7–38.0 | /100 | M | $3.06 \times 10^{-6}$ |
| ChiralBench-150, vs PBCNet2.0 | 150 | 82 → 116/150 | +22.67 | 12.0–32.7 | /100 | M | $5.85 \times 10^{-5}$ |
| ChiralBench-150, vs Vina | 150 | 83 → 116/150 | +22.00 | 12.0–31.3 | /100 | M | $3.76 \times 10^{-5}$ |
| ChiralBench-150, vs GNINA CNNaff | 150 | 89 → 116/150 | +18.00 | 8.7–27.3 | /100 | M | $4.60 \times 10^{-4}$ |
| ChiralBench-150, +Pot, alternate seed | 150 | 88 → 116/150 | +18.67 | 8.0–29.3 | /100 | M | 0.00152 |
| ChiralBench-150, regret saved | 150 | — | 0.693 | 0.412–0.969 | log | W | $2.53 \times 10^{-5}$ |
| Balanced racemate screen, NPV | 38 | 27/38 | 71.1 | 55.2–83.0 | % | F | 0.00193 |
| Core-51, unanimous consensus | 27 | 24/27 | 88.9 | 71.9–96.1 | % | B | $4.92 \times 10^{-5}$ |

Arrows run from comparator to outcome. Rates have Wilson 95% confidence intervals (CIs). Mean paired differences have bootstrap CIs (10,000 resamples). pp denotes percentage points. Design comparisons use PR versus default. StereoCube validity compares PR with +Pot.

Two-sided tests use the binomial distribution against 50% (B), McNemar (M), Fisher (F), Wilcoxon signed ranks (W) or exact sign flips (S). R is the exact Poisson-binomial right tail for top-1 selection. MC uses 100,000 two-sided sign-flip draws. Axial W tests use paired strain differences. Pocket agreement tests association with the preferred hand in refolding.

FEP+ gives the change in within-target centered mean absolute error relative to Boltz-2. The four-target analysis excludes BACE. ChiralBench-150 compares MMFF94 with each method for syntheses avoided per 100 cliffs (M) and with Boltz-2 +Pot for regret saved (W). PBCNet2.0 uses co-folded poses. The racemate screen uses 51 cliffs and 51 flat controls, with NPV among pairs below 30 kcal $mol^{-1}$. Rank and linear associations referenced in Figs. 1c and 3b: randomized-SMILES Pearson $r = -0.95$ (Nesso-1) and $+1.00$ (MirrorBind-Aff); three-regime frustration Kendall’s $W = 0.70$ (within-pair SD permutation $P = 0.00100$); flip-to-strain spillover Spearman $\rho = -0.66$ (Boltz-2, $P = 1.74 \times 10^{-7}$) and $-0.62$ (Protenix-v1, $P = 1.45 \times 10^{-6}$).

**Supplementary Table 3**

### Human dual-stereoisomer co-crystals, clinical drugs and pyramidal sulfoxide audit

#### 3.1 Human dual-stereoisomer co-crystals and predicted distomer poses

Each row pairs an experimental eutomer (EUT) with its distomer (DIS) in the same human target. Pairs are ordered by the displacement of the common scaffold after pocket alignment.

| UniProt | EUT PDB | DIS PDB | E res. | D res. | Shift | E strain | D strain | D RMSD | PB | Recovered |
|---|---|---|---|---|---|---|---|---|---|---|
| Q08499 | 2FM0 | 2FM5 | 2.00 | 2.03 | 0.47 | 83.3 | 82.8 | 1.32 | Yes | Yes |
| O60674 | 6WTN | 6VSN | 1.83 | 2.50 | 0.65 | 27.3 | 60.7 | 0.81 | Yes | Yes |
| P00918 | 1BNM | 1BNV | 2.60 | 2.40 | 0.75 | 112.6 | 99.5 | 1.76 | Yes | Yes |
| Q04609 | 5ELY | 5D29 | 1.81 | 1.80 | 0.81 | 29.3 | 29.1 | 5.07 | Yes | No |
| Q12830 | 7LPK | 7LRK | 1.39 | 1.44 | 1.05 | 80.3 | 78.6 | 1.21 | Yes | Yes |
| P00742 | 2Y7Z | 2Y80 | 1.84 | 1.90 | 1.23 | 15.3 | 22.2 | 1.55 | Yes | Yes |
| P50613 | 8P77 | 8R9A | 1.80 | 1.71 | 1.35 | 43.0 | 13.7 | 9.00 | Yes | No |
| P06276 | 6I0B | 6I0C | 2.38 | 2.67 | 1.50 | 48.5 | 64.0 | 1.75 | Yes | Yes |
| P37231 | 2I4J | 2I4P | 2.10 | 2.10 | 1.72 | 34.4 | 62.6 | 1.78 | Yes | Yes |
| Q04609 | 6F5L | 6ETY | 1.63 | 1.68 | 1.90 | 37.5 | 40.5 | 2.36 | Yes | No |
| P00918 | 5N0D | 5N0E | 1.70 | 1.75 | 1.93 | 20.6 | 21.8 | 0.50 | Yes | Yes |
| Q16539 | 3FMM | 3FML | 2.00 | 2.10 | 2.02 | 38.2 | 40.6 | 0.54 | Yes | Yes |
| P45452 | 5UWL | 5UWM | 2.55 | 1.62 | 2.08 | 31.8 | 29.5 | 2.08 | Yes | No |
| Q00987 | 4ODF | 4OGT | 2.20 | 1.54 | 2.28 | 49.5 | 40.4 | 0.65 | Yes | Yes |
| O00255 | 4OG3 | 4OG4 | 2.01 | 1.45 | 2.62 | 20.9 | 41.1 | 2.57 | No | No |
| P29475 | 6NG6 | 6NG4 | 2.04 | 1.78 | 3.19 | 41.4 | 24.0 | 6.71 | Yes | No |
| P04062 | 9FAZ | 9FAY | 1.63 | 1.40 | 4.14 | 10.4 | 7.3 | 26.84 | Yes | No |
| O00482 | 5L11 | 6VC2 | 1.85 | 1.70 | 4.76 | 13.3 | 50.6 | 4.81 | No | No |
| P03372 | 6DFN | 6DF6 | 2.10 | 2.50 | 5.03 | 21.7 | 27.9 | 1.35 | Yes | Yes |
| O94925 | 5FI2 | 5FI6 | 2.50 | 2.52 | 10.67 | 121.0 | 107.7 | 3.63 | Yes | No |

E and D denote eutomer and distomer. Resolution (res.), scaffold shift and RMSD are in Å. Shift accounts for ligand symmetry. The horizontal rule separates conserved scaffolds (<2 Å) from displaced scaffolds (≥2 Å). Strain is the crystal MMFF94 excess energy in kcal $mol^{-1}$. RMSD refers to the predicted distomer relative to its own crystal. Recovery requires RMSD below 2 Å and a PoseBusters (PB) pass on the same conformer.

| Scaffold shift | Sampler | Pairs | EUT recovered | DIS recovered | Both pass PB | DIS strain |
|---|---|---|---|---|---|---|
| <2 Å | Default, 3 samples | 11 | 5 | 3 | 0 | 32.1 |
| <2 Å | Default +Pot | 11 | 8 | 9 | 11 | 36.9 |
| <2 Å | PlasticReseat-Sulfoxide | 11 | 8 | 8 | 10 | 34.1 |
| ≥2 Å | Default, 3 samples | 9 | 3 | 3 | 0 | 23.4 |
| ≥2 Å | Default +Pot | 9 | 3 | 3 | 8 | 36.1 |
| ≥2 Å | PlasticReseat-Sulfoxide | 9 | 3 | 3 | 6 | 33.6 |

The comparison uses Boltz-2 with default sampling, default potentials (+Pot) or PlasticReseat with sulfoxide correction. The last column gives median predicted distomer strain in kcal $mol^{-1}$. Sheet S3 lists pocket alignments and individual poses.

##### Supplementary Table 3 (continued)

### Human dual-stereoisomer co-crystals, clinical drugs and pyramidal sulfoxide audit

#### 3.2 Reversible clinical drugs and pyramidal sulfur assignments

| Drug | Target | CIP | US pure | ΔpAff | Δstrain | ΔpK | +Pot | PR |
| --- | --- | --- | --- | --- | --- | --- | --- | --- |
| Timolol | ADRB2 | S | Yes | 0.338 | 10.63 | 0.486 | 1 | 1 |
| Levalbuterol (Albuterol) | ADRB2 | R | Yes | 0.087 | 13.59 | 0.587 | 1 | 1 |
| Dexmedetomidine | ADRA2A | S | Yes | 0.474 | −80.10 | −0.220 | 0 | 1 |
| Tamsulosin | ADRA1A | R | Yes | 0.069 | 11.99 | −0.119 | 1 | 1 |
| Levocetirizine | HRH1 | R | Yes | −0.128 | 103.39 | 0.187 | 0 | 1 |
| Pramipexole | DRD3 | S | Yes | −0.067 | 5.02 | 0.286 | 1 | 1 |
| Ramelteon | MTNR1A | S | Yes | −0.164 | 2.54 | 0.041 | 1 | 1 |
| Escitalopram | SLC6A4 | S | Yes | 0.078 | 472.61 | 1.331 | 0 | 0 |
| Naproxen | PTGS2 | S | Yes | −0.077 | 65.59 | 0.676 | 0 | 1 |
| Sitagliptin | DPP4 | R | Yes | 0.081 | 11.64 | 0.083 | 1 | 1 |
| Propranolol | ADRB2 | S | No | 0.176 | 15.28 | 0.343 | 1 | 1 |
| Carvedilol | ADRB2 | S | No | 0.007 | 1.20 | 0.057 | 1 | 1 |
| Atenolol | ADRB1 | S | No | 0.342 | 1.53 | 0.278 | 1 | 1 |
| Levomethadone (Methadone) | OPRM1 | R | No | 0.068 | 33.13 | 0.384 | 0 | 1 |
| Arbaclofen (Baclofen) | GABBR1 | R | No | 0.111 | 58.96 | 0.792 | 0 | 1 |
| Bicalutamide | AR | R | No | −0.184 | 75.17 | 0.186 | 1 | 0 |

US pure marks the ten drugs marketed as single enantiomers under US FDA approval. CIP gives the eutomer configuration. Boltz-2 Stage 2 ΔpAff and MirrorBind-Aff ΔpK are eutomer minus distomer. MMFF94 Δstrain (kcal $mol^{-1}$) uses the reverse order. The last two columns indicate joint QC5 validity with default potentials (+Pot) or PlasticReseat (PR), where 1 denotes a pass.

#### Pyramidal sulfoxide audit

| Input | UniProt | IUPAC | Legacy | Default | +Pot | RF3 | RF3 QC5 | PR-S | PR-S QC5 |
| --- | --- | --- | --- | --- | --- | --- | --- | --- | --- |
| TMP24_0010 EUT | P15428 | R | S | R | S | S | No | R | Yes |
| TMP24_0010 DIS | P15428 | S | R | R | R | S | Yes | S | Yes |
| TMP24_0011 EUT | P15428 | R | S | R | S | R | Yes | R | Yes |
| TMP24_0011 DIS | P15428 | S | R | R | R | R | No | S | Yes |
| TMP24_0040 EUT | P15428 | R | S | R | S | R | Yes | R | Yes |
| TMP24_0040 DIS | P15428 | S | R | R | R | S | Yes | S | Yes |
| TMP24_0041 EUT | P15428 | R | S | R | S | S | No | R | Yes |
| TMP24_0041 DIS | P15428 | S | R | R | R | S | Yes | S | Yes |
| TMP24_0055 EUT | Q7Z3E1 | R | S | R | S | R | No | R | Yes |
| TMP24_0055 DIS | Q7Z3E1 | S | R | R | R | S | No | S | Yes |
| MB2_0643 EUT | P08173 | R | S | R | S | R | Yes | R | Yes |
| MB2_0643 DIS | P08173 | S | R | R | R | R | No | S | Yes |
| MB2_0686 EUT | P21731 | R | S | R | S | S | No | R | Yes |
| MB2_0686 DIS | P21731 | S | R | R | R | S | No | S | Yes |
| Omeprazole (R) | — | R | S | — | — | — | — | — | — |
| Armodafinil (R) | — | R | S | — | — | — | — | — | — |

IUPAC and Legacy give input CIP assignments. Default, +Pot, RF3 and PR-S (PlasticReseat-Sulfoxide) give predicted sulfur configurations for five patent pairs (TMP) and two training pairs (MB2). RF3 retained sulfur handedness on 9/14 complexes and passed five-criterion validity (RF3 QC5) on 6/14 (43%). The two standalone controls were assessed for restraint direction only.
